# Organizing principles of shared antigen recognition by T cell and natural killer cell receptors

**DOI:** 10.64898/2026.12.08.772445

**Authors:** Amir Asiaee, Elizabeth J. Phillips, Simon A. Mallal

## Abstract

Class I human leukocyte antigen (HLA) molecules provide a shared molecular interface for adaptive antigen recognition and innate immune regulation. Integrating 273 receptor–peptide–HLA structures, immunopeptidomes, combinatorial receptor screens, and human cohorts, we identify two organizing principles of this dual surveillance system. T cell receptors preferentially contact central peptide residues (P4–P6), whereas killer cell immunoglobulin-like receptors (KIRs) concentrate peptide contacts at P7–P8. HLA-C constrains these C-terminal positions more strongly than HLA-A or HLA-B, with independent residue preferences reproducing increased projected self-peptide compatibility with inhibitory KIR2DL2. Activating KIR2DS1 and KIR2DS4 recognize under 4% of tested residue pairs, while NKG2C-selected HLA-E ligands show twice the positional sequence constraint of NKG2A-selected ligands. In HIV-1 cohorts, HLA-B tracks stronger T cell responses, whereas HLA-C2 and Bw4 associate with smaller intact viral reservoirs on therapy. Spatial partitioning and asymmetric receptor selectivity thus enable one antigen-presentation system to support complementary immune surveillance.

**One-Sentence Summary:** Spatial partitioning of peptide information and asymmetric receptor selectivity organize innate and adaptive surveillance across the shared HLA class I interface.

## Introduction

Nucleated human cells continuously sample intracellular proteins by displaying short peptides— predominantly nine-amino-acid nonamers (positions P1 through P9)—on cell-surface human leukocyte antigen class I (**HLA-I**) molecules. Two distinct lymphocyte lineages engage peptide–HLA (**pHLA**) complexes on the same HLA allotypes—reading either identical peptides or distinct overlapping length variants [1, 2]—with opposite signaling defaults [3–5]. Clonotypic *αβ* T-cell receptors (**TCRs**) on CD8^+^ cytotoxic T lymphocytes (**CTLs**) trigger adaptive killing when foreign peptides appear on polymorphic HLA-A, HLA-B, or HLA-C, or on nearly monomorphic non-classical HLA-E [4, 6, 7]. In parallel, germline-encoded natural killer (**NK**) receptors inspect overlapping pHLA allotypes to calibrate both missing-self functional education (**licensing**) and acute innate cytotoxicity. Inhibitory killer-cell immunoglobulin-like receptors (**KIR2DL2** and **KIR2DL3** on Group C1 HLA-C; **KIR2DL1** on Group C2 HLA-C; and **KIR3DL1** on **Bw4** allotypes, as opposed to non-KIR3DL1-binding **Bw6** allotypes) monitor classical pHLA alongside activating **KIR2DS1, KIR2DS2**, and **KIR2DS4** [8–13]. Meanwhile, heterodimeric C-type lectin receptors—**CD94/NKG2A** (inhibitory) and **CD94/NKG2C** (activating)—read HLA-E loaded with class I HLA signal-peptide nonamers (**VL9**) or viral mimics [14–18].

Recent structural and functional studies have overturned the view that NK receptors ignore bound peptide sequence. Early peptide-antagonism, eluted-ligand, and structural plasticity work showed that C-terminal HLA-C peptide residues tune KIR2DL2/2DL3 docking [19–21], while neoantigen TCRs also distinguish Group C1 from Group C2 HLA-C [22]. Combinatorial substitutions at P7 and P8 on HLA-C revealed that KIR2DL1 tolerates most side-chain pairs on Group C2, whereas KIR2DL2, KIR2DL3, and activating KIR2DS receptors bind narrow peptide subsets [23, 24]. On HLA-Bw4, buried heavy-chain polymorphisms reshape C-terminal presentation for KIR3DL1 [25], positional P7×P8 screens on HLA-B*57:01 and HLA-A*24:02 map strong KIR3DL1 peptide selectivity [26], and machine-learning models predict KIR–pHLA binding from heavy-chain and peptide sequence [27, 28]. Pocket mutagenesis in HLA-B*57:01 further showed that single groove substitutions separately tune TCR versus KIR3DL1 recognition of HIV-1 epitopes [29]. On HLA-E, biophysical assays show shared yet subtly tuned peptide repertoires between human HLA-E and macaque Mamu-E [30]. Meanwhile, yeast-display selections, human cytomegalovirus (**HCMV**) UL40 leader mimics, and signal-peptide genetics show that peptide sequence separates CD94/NKG2A inhibition from CD94/NKG2C activation [16, 18, 31]. Clinically, these dual-receptor axes sit at the center of HIV-1 adaptation and reservoir persistence [32–39], as well as Epstein–Barr virus (**EBV**) lymphoproliferation and multiple sclerosis risk [40–43]. Keystone Epitope Theory proposes that recurrent presentation of epitopes from particular persistent organisms, including herpesviruses, can help maintain local cross-recognizing T-cell populations and consequential relationships with NK cells that shape responses to other organisms [44–48]. Viral adaptation offers a probe to identify recognition relationships that matter in such encounters, and here we quantify the molecular recognition-capacity layer of that framework.

Despite these advances, each experimental layer has been analyzed in isolation, leaving four quantitative questions open. First, across human receptor–pHLA structures, how sharply do TCRs, KIRs, and CD94/NKG2 divide buried surface area between the HLA heavy chain and peptide positions P1–P9 once allotype oversampling is balanced? Second, whereas prior studies profiled motifs across mono-allelic and deconvolved immunopeptidomes [49–53], do mass-spectrometry (**MS**) eluates from mono-allelic human lines show stronger P7–P8 groove specificity on HLA-C than on HLA-A or HLA-B when peptide counts are matched across alleles? Third, when experimental P7×P8 KIR panels are projected onto eluted self-repertoires, do single-pocket P7 and P8 preferences suffice to sustain inhibitory KIR2DL2 compatibility without pairwise P7–P8 coupling (**epistasis**)? Fourth, across multi-ethnic HIV-1 interferon-*γ* enzyme-linked immunospot (**ELISpot**) screens [54, 55], do these biophysical rules parallel HLA-B dominance in CD8^+^ T-cell recognition [55] alongside HLA-C2, HLA-Bw4, and HLA-E associations in HIV-1 reservoirs, EBV lymphomas, and multiple sclerosis?

Here, we integrate four orthogonal public datasets to test a unified model of dual receptor sensing (Table 1). We combine 273 contact-verified ternary X-ray and cryo-electron microscopy (**cryo-EM**) depositions (267 distinct structural states) with 134,058 unmodified nonamer peptide–allele memberships. Those eluates include 108 primary mono-allelic cell-line profiles with ≥ 500 peptides (83 Sarkizova and 25 Pyke lines) plus independent HLA-C and HLA-E cohorts. We pair these datasets with 3,444 measured P7×P8 KIR pairs and multi-round HLA-E yeast-display sequencing, then compare the resulting maps against human HIV-1, EBV, transplant, and UK Biobank (*N* = 487, 144) cohorts. TCRs and KIRs favor distinct regions along extended nonamers, separating the central TCR-contact core (P4–P6) from the C-terminal NK gate (P7–P8). When eluted peptide counts are equalized to 500 peptides per allele, HLA-C allocates more groove specificity to P7–P8 than HLA-A or HLA-B, raising projected KIR2DL2 compatibility on Group C1 to the level reproduced by independent single-pocket P7 and P8 frequencies. Across NK families, activating KIR2DS1/4 recognize only sparse P7×P8 subsets on HLA-C. In Round-3 HLA-E yeast display, activating CD94/NKG2C shows 2.07-fold higher positional sequence divergence than inhibitory CD94/NKG2A, paralleling complementary T-cell and NK associations in chronic infection and autoimmunity.

**Table 1.**
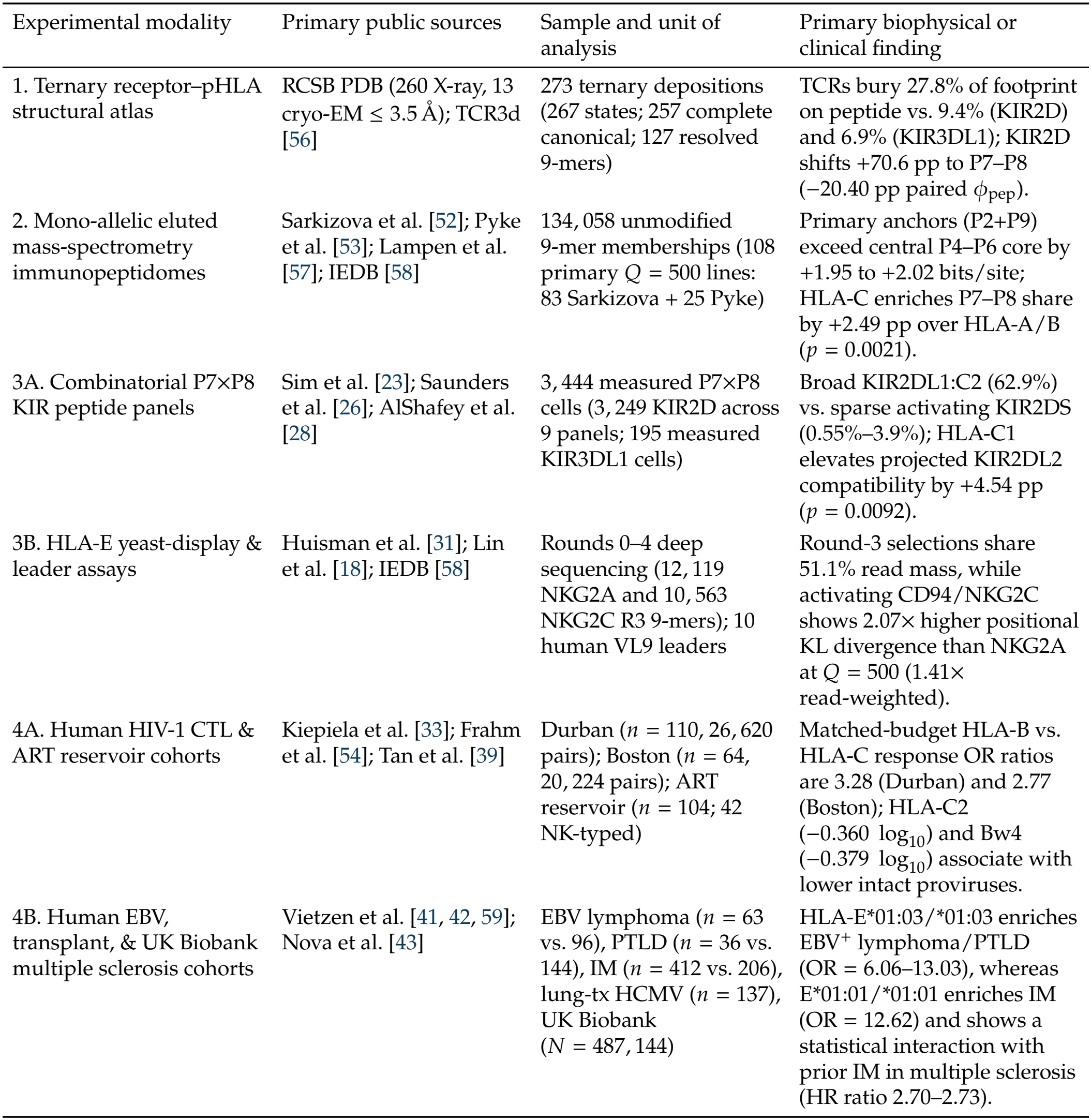
Multi-modal experimental architecture resolving human T-cell and natural killer receptor interoperability across shared peptide–HLA surfaces. Each modality pairs public structural, mass-spectrometric, biochemical, or human clinical data with cluster- or quota-controlled estimators (Materials and Methods). Abbreviations: pp, percentage points; KL, Kullback–Leibler divergence; ART, antiretroviral therapy; IM, infectious mononucleosis; PTLD, post-transplant lymphoproliferative disorder. Full sensitivity analyses appear in Figs. S1–S3 and Tables S1–S6.

| Experimental modality | Primary public sources | Sample and unit of analysis | Primary biophysical or clinical finding |
|---|---|---|---|
| 1. Ternary receptor–pHLA structural atlas | RCSB PDB (260 X-ray, 13 cryo-EM ≤ 3.5 Å); TCR3d [56] | 273 ternary depositions (267 states; 257 complete canonical; 127 resolved 9-mers) | TCRs bury 27.8% of footprint on peptide vs. 9.4% (KIR2D) and 6.9% (KIR3DL1); KIR2D shifts +70.6 pp to P7–P8 (−20.40 pp paired *ϕ*<sub>pep</sub>). |
| 2. Mono-allelic eluted mass-spectrometry immunopeptidomes | Sarkizova et al. [52]; Pyke et al. [53]; Lampen et al. [57]; IEDB [58] | 134,058 unmodified 9-mer memberships (108 primary *Q* = 500 lines: 83 Sarkizova + 25 Pyke) | Primary anchors (P2+P9) exceed central P4–P6 core by +1.95 to +2.02 bits/site; HLA-C enriches P7–P8 share by +2.49 pp over HLA-A/B (*p* = 0.0021). |
| 3A. Combinatorial P7×P8 KIR peptide panels | Sim et al. [23]; Saunders et al. [26]; AlShafey et al. [28] | 3,444 measured P7×P8 cells (3,249 KIR2D across 9 panels; 195 measured KIR3DL1 cells) | Broad KIR2DL1:C2 (62.9%) vs. sparse activating KIR2DS (0.55%–3.9%); HLA-C1 elevates projected KIR2DL2 compatibility by +4.54 pp (*p* = 0.0092). |
| 3B. HLA-E yeast-display & leader assays | Huisman et al. [31]; Lin et al. [18]; IEDB [58] | Rounds 0–4 deep sequencing (12,119 NKG2A and 10,563 NKG2C R3 9-mers); 10 human VL9 leaders | Round-3 selections share 51.1% read mass, while activating CD94/NKG2C shows 2.07× higher positional KL divergence than NKG2A at *Q* = 500 (1.41× read-weighted). |
| 4A. Human HIV-1 CTL & ART reservoir cohorts | Kiepiela et al. [33]; Frahm et al. [54]; Tan et al. [39] | Durban (*n* = 110, 26,620 pairs); Boston (*n* = 64, 20,224 pairs); ART reservoir (*n* = 104; 42 NK-typed) | Matched-budget HLA-B vs. HLA-C response OR ratios are 3.28 (Durban) and 2.77 (Boston); HLA-C2 (−0.360 log<sub>10</sub>) and Bw4 (−0.379 log<sub>10</sub>) associate with lower intact proviruses. |
| 4B. Human EBV, transplant, & UK Biobank multiple sclerosis cohorts | Vietzen et al. [41, 42, 59]; Nova et al. [43] | EBV lymphoma (*n* = 63 vs. 96), PTLD (*n* = 36 vs. 144), IM (*n* = 412 vs. 206), lung-tx HCMV (*n* = 137), UK Biobank (*N* = 487,144) | HLA-E*01:03/*01:03 enriches EBV<sup>+</sup> lymphoma/PTLD (OR = 6.06–13.03), whereas E*01:01/*01:01 enriches IM (OR = 12.62) and shows a statistical interaction with prior IM in multiple sclerosis (HR ratio 2.70–2.73). |

## Results

### Ternary crystal and cryo-EM structures separate central TCR contacts from C-terminal KIR gating

To compare adaptive and innate receptor binding directly from atomic coordinates, we screened candidate depositions in the Research Collaboratory for Structural Bioinformatics Protein Data Bank (**RCSB PDB**; Materials and Methods [56]). We curated 273 contact-verified ternary X-ray and cryo-EM structures resolved at ≤ 3.5 Å (Figure 1A and Table 1). This ensemble spans TCR–pHLA, KIR2D and KIR3DL1–pHLA, and one high-resolution CD94/NKG2A–pHLA-E crystal structure. A second lower-resolution HLA-E complex was reserved for sensitivity checks [14, 15]. We collapsed redundant copies to distinct receptor–pHLA states and focused primary positional analyses on two-field HLA-resolved nonamers (full deposition counts appear in Table 1 and Table S1). Because structural archives heavily oversample common alleles, we averaged measurements within each receptor-family × two-field parental HLA cluster before computing equal-cluster family means (Materials and Methods).

**Figure 1.**
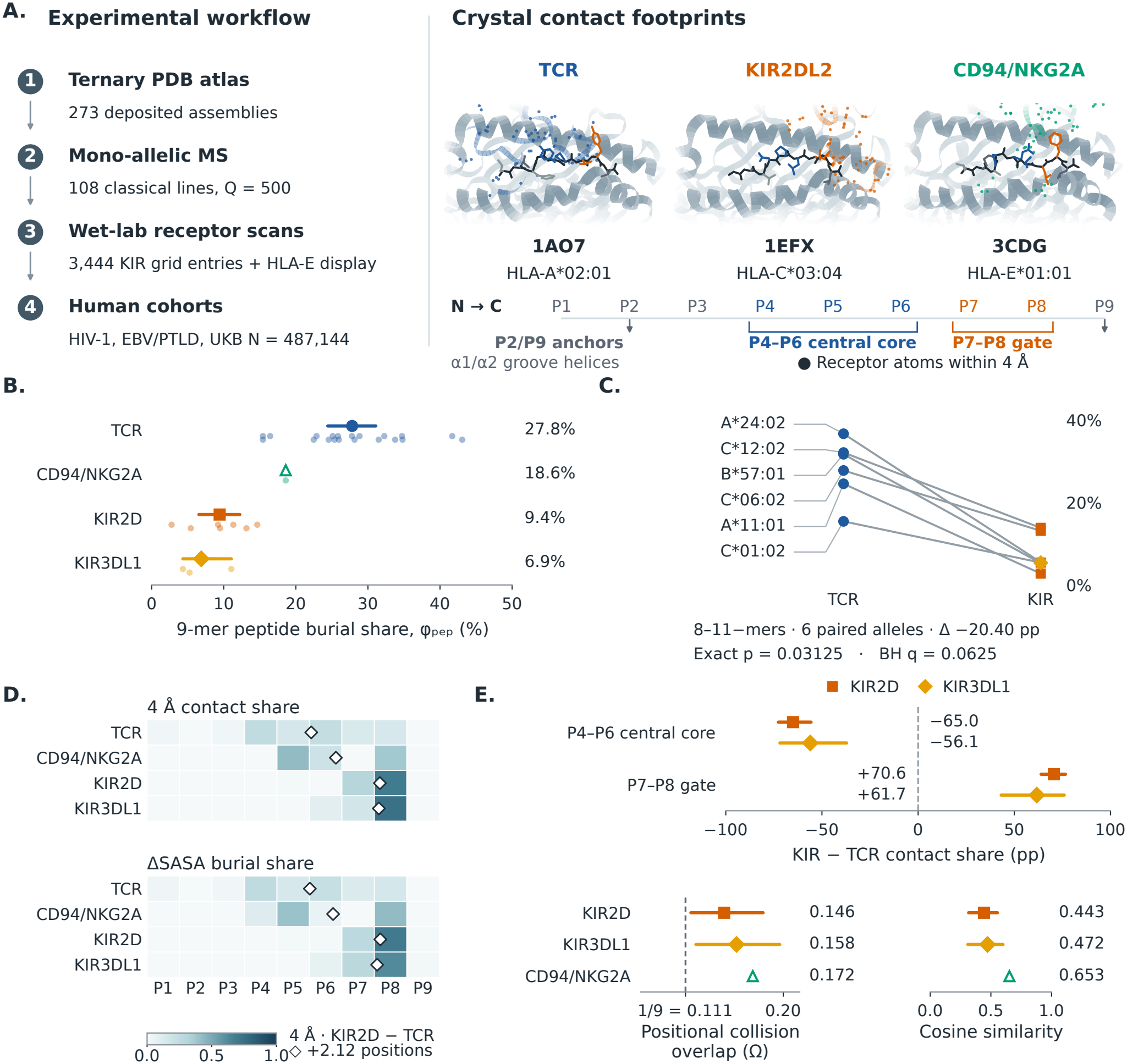
Atomic receptor–pHLA structures separate central P4–P6 TCR recognition from C-terminal P7–P8 KIR gating. **A**. Four-modality study design (left) paired with aligned ternary crystal coordinates (right) for TCR–HLA-A*02:01 (1AO7), KIR2DL2–HLA-C*03:04 (1EFX), and CD94/NKG2A–HLA-E*01:01 (3CDG) in a common N-to-C nonamer register highlighting P2/P9 groove anchors, central TCR-contact core positions (P4–P6), and the C-terminal NK gate (P7–P8). **B**. Cluster-weighted ligand-side peptide burial share *ϕ*_pep_ = ΔSASA_pep_/(ΔSASA_pep_ + ΔSASA_HLA_), where ΔSASA denotes receptor-buried solvent-accessible surface area, across resolved nonamer states for TCR (20 clusters, 107 states), CD94/NKG2A (1 cluster, 3CDG), KIR2D (7 clusters, 16 states), and KIR3DL1 (3 clusters, 7 states); bars show 95% cluster-bootstrap confidence intervals. **C**. Paired within-allele comparison of *ϕ*_pep_ across all six sequence-verified parental HLA allotypes represented in both TCR and KIR 8–11-mer structures (mean difference −20.40 percentage points, exact two-sided sign-flip *p* = 0.03125, Benjamini–Hochberg [**BH**] *q* = 0.0625). **D**. Cluster-equalized nonamer positional share profiles across P1–P9 for 4.0 Å heavy-atom contacts (top) and ΔSASA burial (bottom), with open diamonds marking family contact centroids (KIR2D − TCR = +2.12 positions, 95% CI +1.76 to +2.44). **E**. Top: sub-peptide 4.0 Å contact-share differences (KIR − TCR, percentage points) at central TCR-contact core positions (P4–P6) and the C-terminal gate (P7–P8). Bottom-left: positional collision overlap 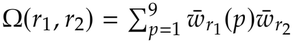 (*p*) over cluster-mean contact shares 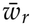(*p*) (dashed line marks the descriptive uniform baseline 1/9 ≈ 0.111). Bottom-right: ℓ_2_-normalized cosine similarity *S*_cos_(*r*_1_, *r*_2_) (bars show 95% cluster-bootstrap CIs; open triangles denote descriptive single-cluster 3CDG estimates). See also Fig. S1 and Table S1.

We first measured what fraction of each receptor’s buried surface area contacts the peptide rather than the HLA heavy chain (*ϕ*_pep_; Figure 1B and Table S1). Across cluster-weighted nonamers, TCRs placed 27.8% of their pHLA burial on the peptide. By contrast, KIR2D and KIR3DL1 placed only 9.4% and 6.9% on the peptide, dedicating over 90% of their measured interface to the HLA heavy chain. On HLA-E, CD94/NKG2A occupied an intermediate regime (*ϕ*_pep_ = 18.6%), where the invariant CD94 subunit supplied nearly all heavy-atom peptide contacts (Table S1). To test whether locus differences among unpaired structures drove this gap, we compared KIR and TCR complexes solved on the exact same parental HLA allotype across canonical peptide lengths (Figure 1C). KIRs buried a smaller peptide fraction than TCRs in all six sequence-verified shared allotypes, averaging −20.4 percentage points lower (exact two-sided sign-flip *p* = 0.031, BH *q* = 0.0625). Per-allele values, confidence intervals, and variant sensitivities appear in Figure 1C and Table S1.

Within the peptide footprint itself, adaptive and innate receptors favored distinct nonamer zones (Figure 1D,E). Normalizing heavy-atom contacts across P1–P9 showed that TCRs concentrated on the solvent-exposed central TCR-contact core (P4–P6). By contrast, KIR2D and KIR3DL1 shifted their contact centroids by more than two residue positions toward the C-terminus (+2.12 positions for KIR2D, *p* = 0.00025; Figure 1D). Relative to TCRs, KIR2D raised P7–P8 gate contact share by +70.6 percentage points while reducing central P4–P6 share by −65.0 percentage points (*p* = 0.00025; Table S1). Three-domain KIR3DL1 showed a parallel +61.7 percentage-point shift toward P7–P8 (*p* = 0.0015; Figure 1E and Table S1). Across the nine-position profile, positional collision overlap between KIR2D and TCR remained low (Ω = 0.146, near the uniform reference). Cosine similarity was likewise modest, while Jensen–Shannon divergence remained high (Figure 1E and Table S1). On HLA-E, CD94/NKG2A bridged both zones by contacting P5, P6, and P8 (Figure 1D,E). This C-terminal KIR shift persisted across alternative contact and burial cutoffs, end-aligned canonical peptides, equal-copy asymmetric-unit averaging, and both self and foreign ligands (Note S1, Fig. S1B–D, and Table S1).

### Fixed-quota eluted immunopeptidomes concentrate HLA-C specificity at the P7–P8 natural killer gate

Does antigen presentation specialize peptide repertoires across HLA loci to support both TCR and KIR reading? Sequence-based binding predictors cannot answer this cleanly because neural models inherit locus training imbalances. Moreover, smaller eluted peptide sets artificially inflate standard Kullback–Leibler (**KL**) sequence-conservation scores through finite-sample bias. We therefore analyzed unmodified human nonamers eluted directly from mono-allelic cell lines profiled by MS. To remove sample-size bias, we subsampled every eligible allele to an exact fixed quota (*Q* = 500 nonamers, or *Q* = 200 for transporter-associated-with-antigen-processing [**TAP**]-deficient HLA-E; Materials and Methods). Our primary cohort comprised mono-allelic HLA-A, HLA-B, and HLA-C lines from Sarkizova et al. [52] (83 quota-eligible alleles). We tested out-of-study replication in mono-allelic K562 lines from Pyke et al. [53] (25 lines; 16 shared HLA-A/B allotypes), alongside independent HLA-C and HLA-E datasets [51, 57, 60] (Table 1 and Table S6).

Across all classical loci, groove anchor positions P2 and P9 dominated sequence constraint while leaving the central TCR-contact core (P4–P6) highly diverse (Figure 2A,B and Table S2). At the fixed quota against the human proteome, mean anchor specificity at P2 and P9 exceeded P4–P6 by +1.946 bits/site across the Sarkizova alleles (*p* = 0.0001). Consequently, P4–P6 carried only a minor fraction of total groove information across classical HLA groups (Figure 2C). This anchor-versus-core split replicated out-of-study at +2.019 bits/site across the Pyke K562 lines (*p* = 0.0001). Across shared allotypes, allele-level shares showed strong cross-study rank concordance for both primary anchors (Spearman *ρ* = 0.815) and the P7–P8 gate (*ρ* = 0.659; Figure 2B). When all classical alleles were pooled without locus stratification, differences between P7–P8 and P4–P6 were small. Moreover, those pooled differences flipped sign across amino-acid alphabets and reference backgrounds (Figure S2D and Table S2). Locus-specific comparison rather than pooled class I averaging is therefore essential.

**Figure 2.**
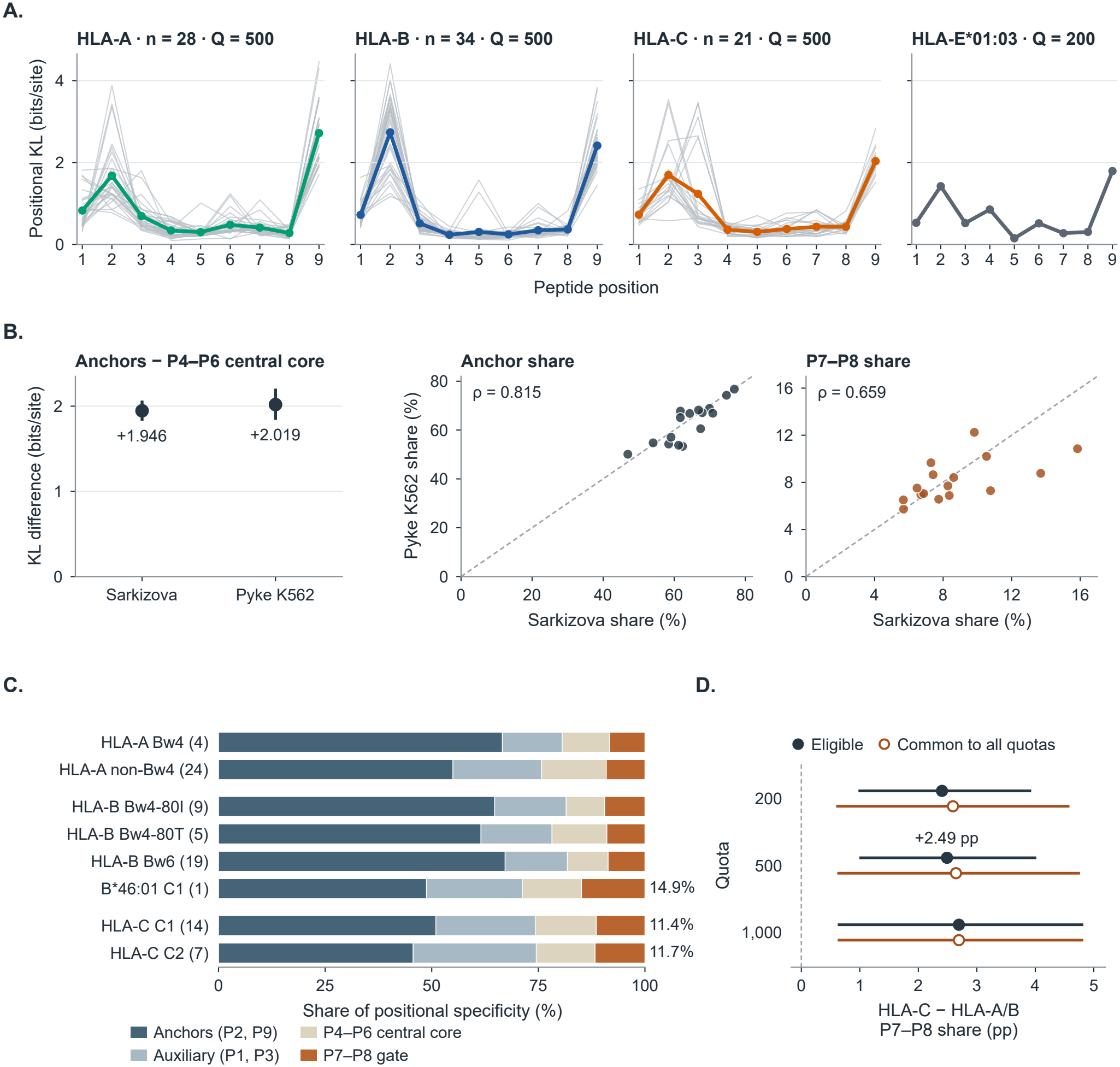
Fixed-quota mono-allelic MS immunopeptidomes preserve a diverse P4–P6 T-cell core while specializing HLA-C at the P7–P8 NK gate. **A**. Position-specific KL specificity 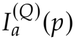 bits/site for allele *a* at peptide quota *Q* = 500 relative to the 20-amino-acid human proteome) across P1–P9 for Sarkizova mono-allelic HLA-A (*n* = 28), HLA-B (*n* = 34), and HLA-C (*n* = 21) lines (thin lines, individual alleles; bold traces, equal-allele locus means), plus TAP-deficient HLA-E*01:03 (*Q* = 200, Lampen cohort). **B**. Left: out-of-study replication of primary anchor (P2+P9) minus central core (P4–P6) specificity in Sarkizova (*n* = 83 alleles, +1.946 bits/site, 95% CI 1.828–2.065) and Pyke K562 (*n* = 25 alleles, +2.019 bits/site, 95% CI 1.838–2.205). Right: cross-study concordance across the 16 shared allotypes for anchor share (Spearman *ρ* = 0.815, *p* = 0.0004) and P7–P8 gate share (*ρ* = 0.659, *p* = 0.0077). **C**. Regional fractions of total allele KL specificity 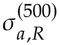 across anchors P2+P9, auxiliary P1+P3, central core P4–P6, and NK gate P7–P8) across eight classical HLA groups, showing elevated P7–P8 gate allocation in HLA-C Group C1 (11.4%), Group C2 (11.7%), and recombinant HLA-B*46:01 (14.9%). **D**. Signed locus contrast (HLA-C − HLA-A/B P7–P8 specificity share, percentage points; bars show 95% CIs) across quotas *Q ∈* {200, 500, 1, 000} on all quota-eligible alleles (filled circles; +2.49 pp, *p* = 0.0021, BH *q* = 0.0084 at *Q* = 500) and on the common 49-allele panel with *N*_*a*_ ≥ 1, 000 (open circles). See also Figure S2 and Table S2.

Stratifying the Sarkizova allotypes into eight functional NK-epitope groups revealed a clear reallocation of groove information in HLA-C (Figure 2C,D). HLA-A and canonical HLA-B groups (Bw4 and Bw6) allocated less than one-tenth of total specificity to P7–P8 (Figure 2C and Table S2). By contrast, pooled HLA-C lines (spanning both Group C1 and Group C2) raised P7–P8 gate share by +2.49 percentage points above pooled HLA-A/B (*p* = 0.0021; group means in Figure 2C,D). Absolute P7+P8 information also rose on HLA-C above HLA-A/B (+0.160 bits, *p* = 0.0073; Table S2). Strikingly, the Southeast Asian recombinant allele HLA-B*46:01—which acquired the C1 KIR epitope from HLA-C via natural gene conversion [61]—adopted an HLA-C-like P7–P8 share of 14.9% (Figure 2C). This HLA-C enrichment held across MS contaminant filters, cysteine-detection controls, finite-sample bias corrections, and alternative peptide quotas (Figure 2D, Note S2, Fig. S2A,B, and Table S2). Within HLA-C (C2 versus C1) and within HLA-B (Bw4 versus Bw6), P7–P8 shares did not differ significantly (Fig. S2E and Table S2), confirming that P7–P8 enrichment spans both sampled HLA-C groups.

### Endogenous HLA-C1 pocket chemistry elevates projected KIR2DL2 self-repertoire compatibility

Why would HLA-C grooves constrain P7 and P8 more tightly than HLA-A or HLA-B? To test how groove chemistry affects receptor binding, we assembled 3,444 experimentally measured P7×P8 peptide–HLA–KIR pairs across eleven panels (Figure 3A, Fig. S2C, and Table S3 [28]). Nine complete cysteine-free matrices from Sim et al. [23] assayed inhibitory KIR2DL1, KIR2DL2, and KIR2DL3 alongside activating KIR2DS1 and KIR2DS4 on Group C1 and Group C2 backbones. Two panels from Saunders et al. [26] contributed 195 experimentally measured pairs of KIR3DL1-mediated NK inhibition on two Bw4-bearing allotypes, excluding unmeasured pairs filled by author model predictions (Table S3).

**Figure 3.**
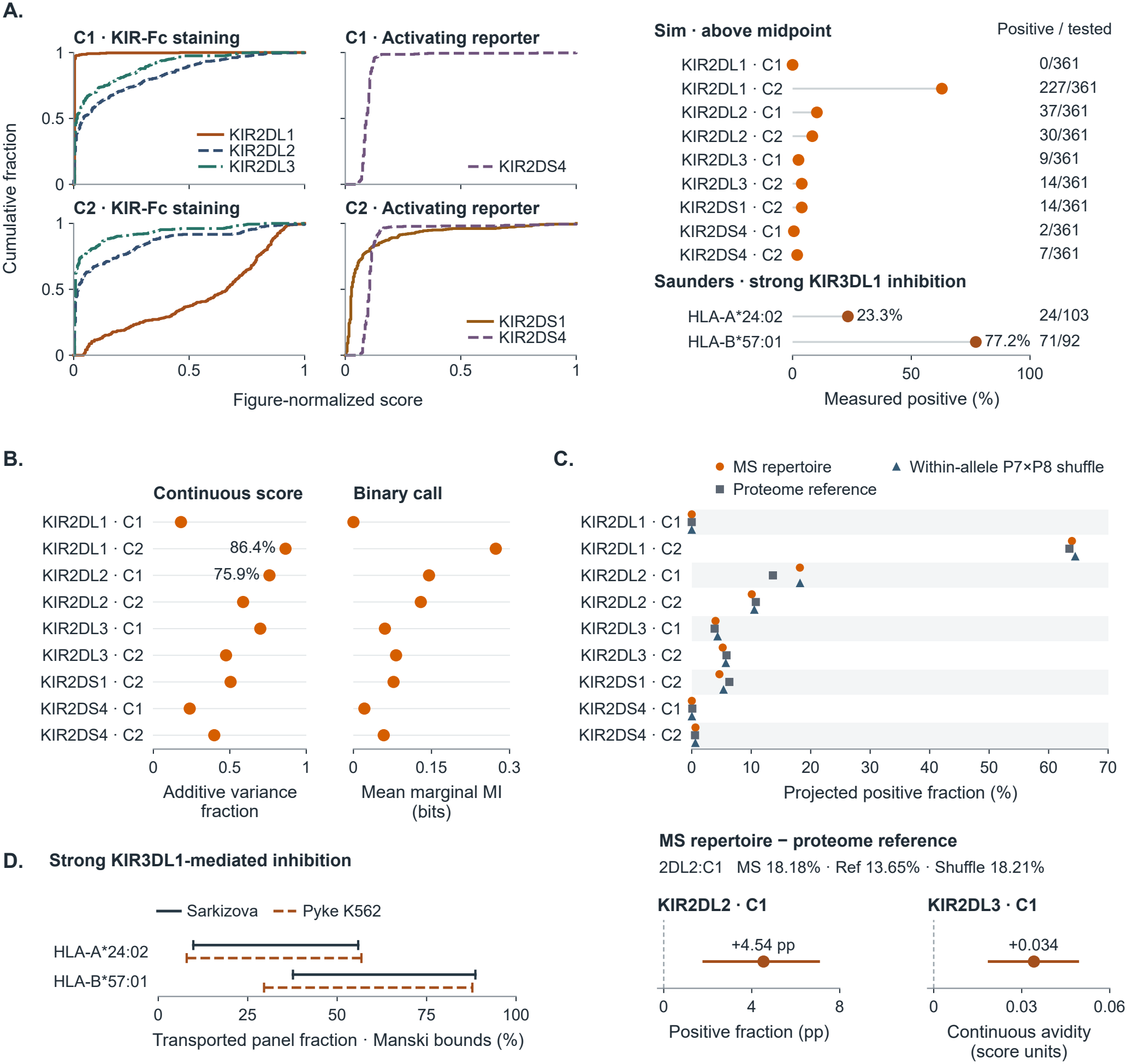
Projecting 3,444 measured P7×P8 KIR interactions onto eluted human self-repertoires reveals groove-driven KIR2DL2 enrichment and sparse activating gates. **A**. Left: empirical cumulative distributions of normalized binding across nine 19 × 19 Sim KIR2D combinatorial P7×P8 panels (3, 249 measured cells stratified by HLA-C1/C2 and inhibitory vs. activating signaling). Right: measured positive fractions (> 0.5 normalized binding in Sim; strong inhibition reducing NK degranulation to 0%–25% of uninhibited parental levels in Saunders, 71/92 on HLA-B*57:01 and 24/103 on HLA-A*24:02). **B**. Two-way additive main-effect variance fraction (P7 +P8 *R*^2^ on continuous scores; left) and mean single-position mutual information (bits on > 0.5 midpoint binary calls; right) across combinatorial KIR panels. **C**. Projected cognate KIR compatibility across fixed-quota (*Q* = 500) Sarkizova mono-allelic MS repertoires comparing observed endogenous P7×P8 distributions (filled circles; bars show 95% allele-bootstrap CIs) against the human proteome product reference (squares) and exact within-allele independent P7×P8 marginal shuffles (triangles). Endogenous HLA-C1 enriches KIR2DL2:C1 by +4.54 pp over proteome (95% CI +1.76 to +7.10, *p* = 0.0092, BH *q* = 0.0275) versus −0.03 pp against marginal shuffle (*p* = 0.939); inset shows continuous KIR2DL3:C1 gain over proteome (+0.034 normalized score units, *p* = 0.0018). **D**. Assumption-free Manski partial-identification bounds accounting for unmeasured grid cells in projected strong KIR3DL1 inhibition across endogenous HLA-B*57:01 ([37.6%, 88.6%], 49.0% measured-cell coverage) and HLA-A*24:02 ([9.8%, 55.9%], 53.9% coverage) MS repertoires in Sarkizova and Pyke K562 lines. See also Figure S2C and Table S3.

Across these panels, NK receptors ordered into three descriptive selectivity tiers within their respective assay readouts (Figure 3A,B and Table S3). Assay thresholds reflected digitized KIR-Fc binding or activating reporter midpoints in Sim et al. and strong degranulation inhibition in Saunders et al. In the broad inhibitory tier, KIR2DL1 bound 62.9% of tested P7×P8 pairs on cognate HLA-C2. KIR3DL1 similarly inhibited 77.2% of measured pairs on HLA-B*57:01. In the intermediate tier, KIR2DL2 bound 10.2% of pairs on HLA-C1 and KIR3DL1 strongly inhibited 23.3% on HLA-A*24:02. In the sparse peptide-specific tier, inhibitory KIR2DL3 on HLA-C1 recognized only 2.5% of pairs. Activating KIR2DS1 and KIR2DS4 were similarly sparse at 0.55% to 3.9% (exact counts appear in Figure 3A and Table S3). Decomposing each HLA-C surface into additive P7 and P8 main effects versus pairwise interaction revealed contrasting architectures (Figure 3B). Additive main effects captured most continuous binding variance for KIR2DL1:C2 (86.4%) and KIR2DL2:C1 (75.9%). By contrast, sparse activating KIR2DS4 relied heavily on specific pairwise P7–P8 combinations (Table S3).

Projecting these wet-lab landscapes onto fixed-quota Sarkizova self-repertoires revealed an asymmetry between Group C2 and Group C1 homeostasis (Figure 3C and Table S3). Because KIR2DL1:C2 is intrinsically permissive, eluted HLA-C2 peptidomes achieved 63.9% compatibility versus 63.5% proteome expectation (*p* = 0.719). By contrast, KIR2DL2:C1 is far narrower on random proteome pairs (13.65%), yet eluted HLA-C1 self-peptidomes raised projected compatibility to 18.18% (+4.54 percentage points over proteome, *p* = 0.0092). To test whether single-pocket preferences suffice without pairwise coupling, we compared observed HLA-C1 peptides against the exact within-allele independent P7×P8 marginal product. Observed and independent-marginal mean compatibility were statistically indistinguishable (18.18% versus 18.21%, *p* = 0.939; Figure 3C). Single-pocket P7 and P8 preferences thus reproduce the elevated mean projected compatibility on HLA-C1. Continuous KIR2DL3:C1 scores likewise exceeded proteome expectation while matching the independent-marginal baseline (Figure 3C inset). By contrast, HLA-C2 self-peptidomes modestly depleted projected activating KIR2DS1 ligands (4.65% versus 6.33%; Table S3). Because Saunders KIR3DL1 panels covered roughly half of eluted self-peptidome mass, we computed assumption-free Manski partial-identification bounds [62] over unmeasured pairs. These worst-to-best-case bounds spanned [37.6%, 88.6%] on HLA-B*57:01 versus [9.8%, 55.9%] on HLA-A*24:02, overlapping because of unmeasured grid cells rather than sampling error (Figure 3D and Table S3). Thus, HLA-C1 single-pocket preferences reproduce the elevated projected compatibility for inhibitory KIR2DL2/2DL3 while keeping projected activating KIR2DS engagement rare.

### Activating CD94/NKG2C shows twofold higher positional divergence than inhibitory CD94/NKG2A on HLA-E

We next asked whether non-classical HLA-E enforces an analogous inhibitory-versus-activating selectivity gap. We reanalyzed HLA-E*01:03 yeast-display deep-sequencing counts from Huisman et al. [31] across unselected R0 and four rounds of parallel receptor selection, including homologous and receptor-switched final-round branches (Figure 4A–C and Table S4).

**Figure 4.**
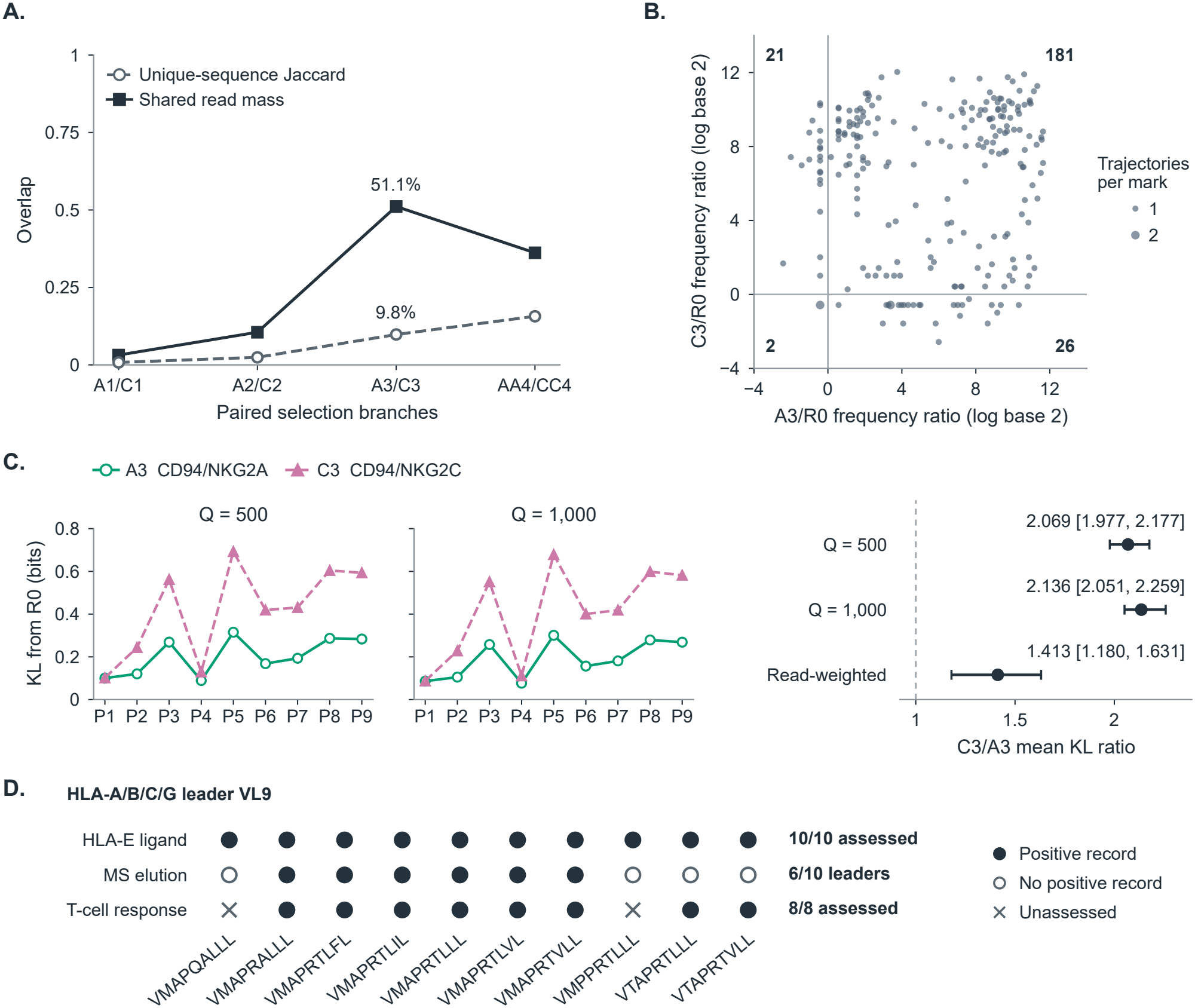
HLA-E yeast-display selections converge on shared top binders while activating CD94/NKG2C enforces twofold stricter positional specificity than inhibitory CD94/NKG2A. **A**. Trajectory of shared read-mass overlap ( Σ_*s*_ min(*p*_*A*_(*s*), *p*_*C*_(*s*))) and unique-sequence Jaccard index across parallel CD94/NKG2A and CD94/NKG2C nonamer selection rounds (R1 through R3 and homologous Round 4 AA4 vs. CC4; read-mass overlap reaches 51.1% across 2, 025 shared sequences at Round 3). **B**. Equal-aspect log_2_ fold-change phase diagram relative to unselected R0 across all 230 canonical nonamers directly observed in R0, A3, and C3 (181 enriched in both receptors, 26 enriched in NKG2A alone, 21 in NKG2C alone, and 2 in neither). **C**. Left: per-position KL divergence from the Jeffreys-smoothed (+0.5 pseudocount) unique R0 library (bits/site across P1–P9) under uniform without-replacement unique-sequence subsampling at *Q* = 500 and *Q* = 1, 000 for Round-3 NKG2A (A3) and NKG2C (C3). Right: sequence-bootstrap C3/A3 mean-KL ratios (bars show 95% CIs) under *Q* = 500 (2.069, 1.977–2.177), *Q* = 1, 000 (2.136, 2.051–2.259), and read-count weighting (1.413, 1.180–1.631). **D**. Evidence matrix across the 10 distinct human class I HLA-A/B/C/G signal-peptide VL9 nonamers compiled from Lin et al. and Immune Epitope Database (**IEDB**) archives (10/10 with at least one positive HLA-E ligand record, 6/10 confirmed by MS elution, and 8/8 assessed peptides with at least one positive human T-cell assay record). See also Fig. S3 and Table S4.

Across rounds, inhibitory and activating HLA-E selections converged onto a shared core of enriched ligands while diverging sharply in sequence breadth (Figure 4A,B). By Round 3, shared read-mass overlap between NKG2A and NKG2C reached 51.1% despite modest unique-sequence Jaccard overlap (Figure 4A). Among nonamers detected in all three libraries (R0, A3, and C3), most enriched under both receptors (Figure 4B). To compare sequence stringency free of library-size bias, we computed position-specific KL divergence from the smoothed unselected R0 library across fixed-quota draws of unique selected nonamers (Figure 4C and Table S4). Round-3 activating CD94/NKG2C reached 0.420 bits/site versus 0.203 bits/site for inhibitory CD94/NKG2A—a 2.07-fold higher positional sequence constraint (exclusive-sequence permutation *p* = 0.00020). Every position from P1 through P9 showed higher divergence in C3 than in A3 (directional paired sign-flip *p* = 0.0039). Separation peaked at P3, P5, P6, P8, and P9 (Table S4). Under empirical read-count weighting, NKG2C remained 1.41-fold more constrained than NKG2A. This excess persisted across all alternative quotas, bias corrections, and amino-acid alphabets (Figure 4C, Note S3, Fig. S3A,B, and Table S4).

Finally, to verify that natural HLA-E leader ligands also engage adaptive immunity, we cross-referenced all ten human class I HLA-A/B/C/G leader VL9 nonamers [18] against Immune Epitope Database (**IEDB**) archives [58]. Every leader carried positive HLA-E ligand records, most were confirmed by MS elution, and all eight leaders assessed for T-cell reactivity carried positive human T-cell assay records (Figure 4D and Table S4). Non-classical HLA-E thus acts as both an asymmetric NK checkpoint switch and a T-cell antigen-presenting molecule whose responding CD8^+^ T cells can themselves be regulated by NK receptors [63, 64].

### Matched-budget HIV-1 cohorts separate HLA-B T-cell dominance from HLA-C2 and Bw4 reservoir associations

Our structural, immunopeptidomic, and receptor-library findings motivate a division-of-labor hypothesis in human viral infection. Specifically, HLA-B and HLA-A should lead CD8^+^ T-cell recognition, whereas NK-educating HLA-C and HLA-B Bw4 ligands are hypothesized to track smaller intact reservoir burden through NK education or KIR-associated preservation of antiviral T-cell responses [10, 65, 66]. Because default binding-predictor thresholds assign unequal numbers of predicted binders across classical loci, we calibrated an equal-stringency score cutoff for every allele (top 1% on a frozen MHCflurry reference panel; Materials and Methods). We then tested these matched-budget calls inside donor-and-peptide fixed-effects logistic models across two whole-proteome HIV-1 interferon-*γ* ELISpot cohorts: Durban Clade C [33] and Boston Clade B [54]. Under matched cutoffs, the B-versus-C ratio of call-associated response odds ratios strongly favored HLA-B in both Durban (OR ratio = 3.28, *p* = 0.00030) and Boston (2.77, *p* < 10^−6^; Figure 5A and Table S5). HLA-B also outperformed HLA-A in both cohorts, whereas HLA-A versus HLA-C was less consistent (Figure 5A and Table S5). Stratifying alleles along NK-receptor dimorphisms showed no significant T-cell difference for Group C1 versus Group C2 or for the binary HLA-B leader dimorphism (−21M versus −21T, which captures only part of continuous HLA-I signal-peptide variation [67]). By contrast, HLA-B Bw4 trailed Bw6 in Durban (OR ratio = 0.42, *p* = 0.010) and did not differ significantly in Boston (Figure 5B and Table S5).

**Figure 5.**
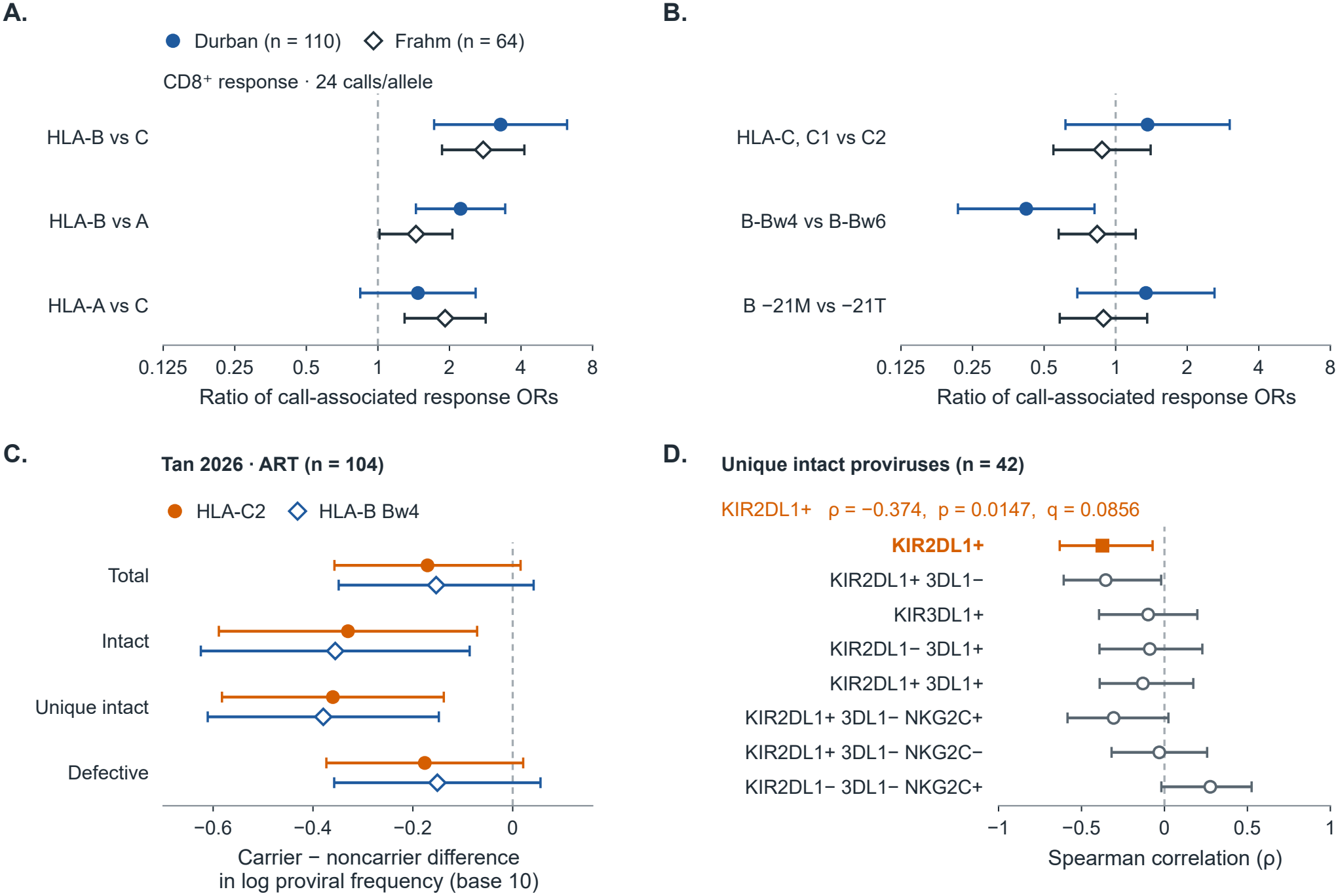
Human HIV-1 cohorts separate HLA-B dominance in CD8^+^ T-cell recognition from HLA-C2 and HLA-Bw4 associations with intact proviral reservoirs. **A**. Donor-and-peptide fixed-effects CD8^+^ T-cell response odds ratios (bars show two-way clustered 95% CIs) under an equalized 24-call per-allele presentation budget comparing HLA-B, HLA-A, and HLA-C in Durban Clade C (110 informative donors with mixed OLP responses, 26, 620 pairs) and Boston Clade B (Frahm, 64 donors, 20, 224 pairs). **B**. Matched-budget CD8^+^ T-cell odds ratios across NK-ligand dimorphisms (HLA-C1 vs. C2, HLA-B Bw4 vs. Bw6, and HLA-B − 21M vs. −21T) in Durban and Boston. **C**. Carrier regression slopes (Δ log_10_ proviruses per 10^6^ CD4^+^ T cells; bars show 95% CIs) for HLA-C2 (KIR2DL1 ligand; −0.360 on clonally deduplicated unique intact proviruses, *p* = 0.00174, BH *q* = 0.00697) and HLA-B Bw4 (KIR3DL1 ligand; −0.379, *p* = 0.00156, BH *q* = 0.00623) across unique intact, total intact, defective, and total proviral compartments in 104 long-term ART-treated adults (Tan cohort). **D**. Spearman rank correlations (bars show 95% bootstrap CIs) between peripheral NK-cell receptor subset frequencies and unique intact HIV-1 proviral DNA across 42 immunophenotyped ART-treated donors (KIR2DL1^+^ *ρ* = −0.374, *p* = 0.0147, BH *q* = 0.0856). See also Figure S3D and Table S5.

When we examined genome-intact HIV-1 proviruses in 104 adults on prolonged antiretroviral therapy (**ART**) from Tan et al. [39], the immunogenetic pattern shifted toward NK-ligand genotypes (Figure 5C,D and Table S5). In separate unadjusted carrier regressions, Group C2 HLA-C (the KIR2DL1 ligand) was associated with a 2.29-fold lower burden of clonally deduplicated unique intact proviruses per million CD4^+^ T cells (*p* = 0.0017). Similarly, HLA-B Bw4 (the KIR3DL1 ligand) was associated with a 2.39-fold lower intact proviral burden (*p* = 0.0016). Full log_10_ slopes and covariate-adjusted sensitivities appear in Figure 5C, Fig. S3D, and Table S5. Defective proviral DNA slopes also trended negative but did not reach statistical significance (Figure 5C and Table S5). Across 42 donors with NK flow cytometry, peripheral KIR2DL1^+^ NK-cell abundance correlated inversely with unique intact proviral burden. This association reached nominal significance (Spearman *ρ* = −0.374, *p* = 0.015, BH *q* = 0.086 across eight subsets; Figure 5D and Table S5). Thus, whereas neither ELISpot cohort showed a significant C1–C2 difference in CD8^+^ T-cell response, C2 and Bw4 ligand carriage track smaller intact HIV-1 reservoirs on ART.

### High- and low-expression HLA-E alleles show opposing clinical associations across EBV lymphoproliferation and multiple sclerosis

Finally, we asked whether the NKG2C-versus-NKG2A selectivity gap aligns with opposing clinical associations of human HLA-E alleles. Higher-surface-stability HLA-E*01:03 (Gly107) and lower-surface-stability HLA-E*01:01 (Arg107) show contrasting disease associations across persistent EBV infection, transplantation, and multiple sclerosis [40–43, 59] (Figure 6 and Table S5).

**Figure 6.**
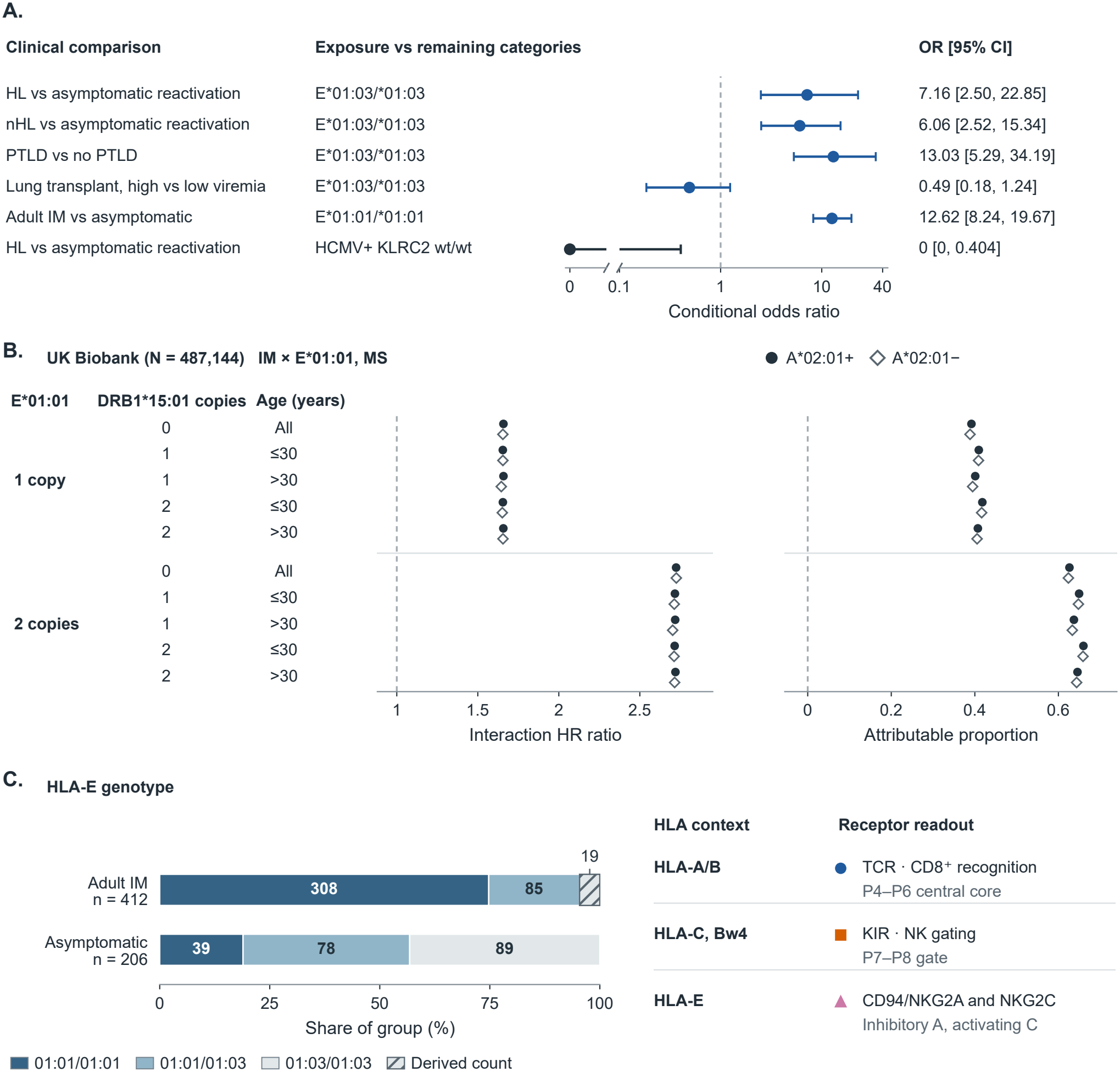
Opposing HLA-E*01:03 and HLA-E*01:01 disease associations across EBV lymphoproliferation, infectious mononucleosis, and UK Biobank multiple sclerosis. **A**. Exact conditional odds ratios (bars show 95% CIs) across Vietzen cohorts for HLA-E*01:03/*01:03 homozygosity in EBV^+^ Hodgkin lymphoma (18/25 vs. 25/96 asymptomatic controls, OR = 7.16, *p* = 3.81 × 10^−5^), EBV^+^ non-Hodgkin lymphoma (26/38 vs. 25/96, OR = 6.06, *p* = 9.16 × 10^−6^), post-transplant lymphoproliferative disorder (**PTLD**, 25/36 vs. 21/144, OR = 13.03, *p* = 3.16 × 10^−10^), and lung-transplant high vs. no/low HCMV viremia (recipient HLA-E*01:03/*01:03, 10/68 vs. 18/69, OR = 0.49, *p* = 0.138). Also shown are the absence of HCMV^+^ *KLRC2*^wt/wt^ in Hodgkin lymphoma (0/25 vs. 29/96, OR = 0, upper 95% CI 0.404, *p* = 0.00051) and HLA-E*01:01/*01:01 risk in adolescent/adult symptomatic IM (308/412 vs. 39/206, OR = 12.62, *p* = 3.71 × 10^−41^). **B**. Point-estimate multiplicative hazard-ratio interaction ratios (HR_11_/[HR_10_HR_01_], left) and attributable proportions due to interaction (AP = RERI/HR_11_, where RERI denotes relative excess risk due to interaction; right) between HLA-E*01:01 dosage (1 vs. 2 copies relative to zero-copy/no-IM reference) and prior IM across 10 covariate profiles per dosage from Nova et al.’s common Cox interaction model (HLA-DRB1*15:01 × HLA-A*02:01 × age in UK Biobank, *N* = 487, 144, 2, 491 multiple sclerosis cases). **C**. Empirical HLA-E genotype distributions in adolescent/adult symptomatic IM (*n* = 412; hatched segment indicates the 19 E*01:03/*01:03 remainder derived from published counts; Note S3) versus EBV-seropositive controls without IM history (*n* = 206; left), paired with a three-axis synthesis of human T-cell and NK receptor coordination across HLA-A/B, HLA-C/Bw4, and HLA-E (right). See also Note S3 and Table S5.

Exact conditional odds-ratio analyses across human EBV and transplant cohorts revealed sharply opposing HLA-E allele patterns (Figure 6A,C and Table S5). Relative to asymptomatic EBV reactivation controls, HLA-E*01:03 homozygosity was strongly enriched in EBV^+^ Hodgkin lymphoma (OR = 7.16) and EBV^+^ non-Hodgkin lymphoma (OR = 6.06; both *p* < 10^−4^). Enrichment was even stronger in post-transplant lymphoproliferative disorder (**PTLD**) compared with PTLD-free recipients (OR = 13.03, *p* < 10^−9^). Case–control genotype counts appear in Figure 6A and Table S5. Simultaneously, wild-type homozygosity at *KLRC2* (encoding NKG2C, which carries a common deletion allele) paired with HCMV seropositivity was absent in both EBV^+^ lymphoma groups (OR = 0, both *p* < 0.001; Table S5). By contrast, recipient HLA-E*01:03 homozygosity showed no significant association with high versus no/low lung-transplant HCMV viremia (Figure 6A and Table S5). Conversely, relative to EBV-seropositive controls without prior infectious mononucleosis (**IM**), HLA-E*01:01 homozygosity strongly elevated adolescent/adult (ages 15–35) symptomatic IM odds (OR = 12.62). Pediatric IM showed a parallel association against the same controls (OR = 11.42; both *p* < 10^−25^; Figure 6A,C and Table S5).

In the UK Biobank cohort (*N* = 487, 144 [43]), neither the crude HLA-E*01:01 homozygote comparison for multiple sclerosis (Table S5) nor Nova et al.’s adjusted analysis of IM diagnosis itself (HR = 0.99 per HLA-E*01:01 copy, *p* = 0.56) showed a main-effect association. However, in Nova et al.’s single fitted Cox interaction model (interaction *p* < 0.001), HLA-E*01:01 dosage strongly amplified the post-IM multiple sclerosis hazard. Evaluated across all ten covariate profiles defined by classical MS HLA risk alleles and follow-up age, one copy multiplied the IM-associated hazard ratio by 1.65–1.66 relative to zero copies. Homozygotes reached multiplicative interaction ratios of 2.70–2.73, corresponding to attributable proportions of 62.4%–66.0% (full per-profile estimates appear in Figure 6B and Table S5).

## Discussion

How a nine-amino-acid peptide presented by a single MHC class I fold supports both clonotypic T-cell surveillance and germline NK-cell regulation has been a central puzzle of human immunogenetics. Combining atomic structures, fixed-quota MS immunopeptidomes, combinatorial receptor screens, and human cohorts resolves this architecture. Dual T-cell and NK-cell coordination rests on three coupled organizational layers: structural partitioning along the peptide, informational groove specialization across HLA loci, and asymmetric receptor selectivity across NK families (Figure 6C). On classical pHLA complexes, TCRs and KIRs separate spatially along extended 9-mer peptides. Across NK families, activating KIR2DS gates on HLA-C remain sparse while activating CD94/NKG2C imposes twofold stricter positional sequence constraint than inhibitory CD94/NKG2A on HLA-E.

First, balancing across HLA allotypes in 273 ternary structures demonstrates that TCRs and KIRs favor distinct shares of the pHLA interface and distinct zones along the peptide register. TCRs place 27.8% of their buried interface on the peptide and focus on the solvent-exposed central TCR-contact core (P4–P6). Two- and three-domain KIRs instead place over 90% of their measured pHLA burial on the HLA heavy chain, a lower peptide-burial share replicated across all six paired parental HLA allotypes (−20.4 percentage points). Along the nonamer register, cluster-weighted KIR contacts shift by more than two residues toward P7–P8 (+70.6 and +61.7 percentage points). This structural partitioning generalizes single-allotype groove mutagenesis in HLA-B*57:01 [29] and aligns with length-variant HIV-1 presentation on HLA-C*12:02, where an 11-mer engages CD8^+^ T cells while an overlapping 10-mer engages KIR2DL2 by shifting a distinct residue pair into the end-anchored C-terminal gate ({*L* − 2, *L* − 1}) [1, 2]. It also suggests a physical basis for why viral substitutions at P4–P6 can alter CD8^+^ T-cell recognition without necessarily perturbing P7–P8 KIR docking [29, 68], whereas P7–P8 variants on HLA-C or HLA-Bw4 can directly modulate KIR2DL/3DL engagement [34, 35].

Second, evaluating mono-allelic eluted MS peptidomes at an equal peptide quota (*Q* = 500) separates genuine locus specialization from sampling-depth artifacts and predictor thresholds. Across both Sarkizova B-cell lines and Pyke K562 lines, primary P2 and P9 anchors exceed central P4–P6 specificity by *∼*2.0 bits/site, preserving high sequence diversity at P4–P6 for adaptive TCR discrimination [69]. Related studies show that HLA anchor architecture also gates endoplasmic reticulum aminopeptidase (**ERAP1/ERAP2**) trimming [70] and cytokine-induced presentation shifts [71]. Eluted HLA-C repertoires (and the C1-recombinant allele HLA-B*46:01 [61]) allocate significantly more specificity to P7–P8 than HLA-A or HLA-B (+2.49 percentage points), persisting across MS contaminant, cysteine-detection, and finite-sample bias controls. Projecting Sim’s combinatorial P7×P8 matrices [23, 24] onto these self-repertoires clarifies why this specialization matters. Group C2 KIR2DL1 is intrinsically broad (63.9% compatibility), whereas Group C1 KIR2DL2 is selective (13.65% on random proteome pairs) and relies on HLA-C1’s independent P7 and P8 pocket preferences to boost projected self-compatibility to 18.18%.

Third, comparing inhibitory and activating NK receptors on shared ligands uncovers a conserved selectivity asymmetry across unrelated receptor families. On classical HLA-C, activating KIR2DS1 and KIR2DS4 recognize only 0.55% to 3.9% of tested P7×P8 pairs. Projected KIR2DS1:C2 ligands are modestly depleted in endogenous HLA-C2 self-peptidomes (4.65% versus 6.33% proteome), while KIR2DS4:C2 remains sparse (0.63% versus 0.55%, *p* = 0.672), consistent with keeping activating triggers rare on self [23]. On non-classical HLA-E, Huisman yeast-display selections [31] show that activating CD94/NKG2C imposes 2.07× stricter positional sequence constraint (KL divergence) than inhibitory CD94/NKG2A at *Q* = 500 (1.41× under read-count weighting).

Fourth, these biophysical asymmetries frame opposing human clinical associations across chronic viral infections and autoimmunity. Inhibitory NKG2A tolerates a broader selected peptide repertoire in yeast display than activating NKG2C [31], even as individual human signal peptides tune HLA-E expression and NKG2 recognition separately [18, 67], whereas adaptive NKG2C^+^ NK expansion is linked to strain-specific HCMV UL40 mimics and intact host *KLRC2* [16, 40, 59]. Higher surface stability on HLA-E*01:03/*01:03 is therefore hypothesized to favor NKG2A checkpoint shielding on latently EBV-infected B cells, aligning with its enrichment in EBV^+^ lymphoma and PTLD [41, 42]. Conversely, lower surface stability on HLA-E*01:01/*01:01 is hypothesized to weaken early HLA-E-mediated control during primary EBV infection, aligning with its strong association with symptomatic IM in selected case–control series [42] and its amplification of post-IM multiple sclerosis hazard in UK Biobank [43]. Within the companion Keystone Epitope Theory framework [48], these structural and receptor-library analyses quantify molecular recognition capacity, while the human cohorts identify clinical settings where that capacity may matter alongside herpesvirus self-mimicry and compartmentalized B-cell presentation [72, 73]. Establishing a full keystone pathway in tissue will require evidence linking recurrent antigen presentation to local T-cell maintenance, cognate cross-recognition, and NK-cell effects on infected-target control, antiviral T-cell survival [65, 66, 74], or tissue injury. Across HIV-1 cohorts shaped by CTL escape and HLA-C expression [32, 33, 36], matching predicted-binder counts across HLA alleles on a frozen reference panel confirms classic HLA-B dominance [55] with *∼*3-fold stronger HLA-B versus HLA-C CD8^+^ T-cell response odds, while HLA-C2 and HLA-B Bw4 carriage track smaller intact proviral reservoirs on ART [39], consistent with either NK education [10] or KIR-associated preservation of antiviral CD8^+^ T-cell lifespan [65, 66]. Vaccine and cell-therapy design should therefore evaluate candidate epitopes across both central P4–P6 TCR recognition and P7–P8 / HLA-E innate checkpoint axes rather than optimizing T-cell binding alone.

Several limitations apply to our conclusions. First, crystallography of CD94/NKG2–pHLA-E remains sparse (*n* = 1 complex at ≤ 3.5 Å, 3CDG, plus 3CII at 4.41 Å, and zero experimental structures of activating CD94/NKG2C). Sequence separation on HLA-E therefore relies on yeast-display deep sequencing rather than paired crystal ensembles or independent biological replicates. Second, combinatorial KIR projections map P7×P8 scores measured on fixed peptide backbones onto diverse eluted self-sequences. For KIR3DL1 [26], where 195 of 800 P7×P8 pairs were measured, we excluded all 605 model-imputed pairs and reported assumption-free worst- and best-case bounds (Manski bounds, [37.6%, 88.6%] on HLA-B*57:01). Third, standard liquid chromatography–tandem mass spectrometry (**LC-MS/MS**) without alkylation under-detects free cysteine residues. Although 19-amino-acid cysteine-conditioned controls confirmed every HLA-C and HLA-E specificity contrast, alkylated immunopeptidomics would refine absolute cysteine frequencies at P7–P8. Finally, human HIV-1 reservoir, EBV lymphoma, and UK Biobank multiple sclerosis associations come from distinct observational cohorts with different endpoints, motivating prospective functional killing assays pairing autologous viral variants with primary KIR^+^ and NKG2A/C^+^ NK subsets.

## Materials and Methods

### Study design and public cohorts

This study reanalyzed de-identified, publicly available macromolecular structures, human cell-line immunopeptidomes, synthetic peptide-receptor screens, and published human clinical immunogenetic cohorts; no new human participants were recruited and no new animal experiments were performed. Human cohort analyses spanned five published clinical study groups:

1. **Durban Clade-C HIV-1 ELISpot cohort** (Los Alamos National Laboratory [**LANL**] Study 4 [33]): chronic HIV-1 subtype-C-infected adults from Durban, South Africa screened across 409 consensus clade-C overlapping peptides (**OLPs**), yielding 110 informative donors with complete four-digit HLA-A, HLA-B, and HLA-C typing and 242 informative OLPs (26, 620 donor–peptide pairs, 1, 217 positive responses) in two-way fixed-effects models.
2. **Boston Clade-B HIV-1 ELISpot cohort** (LANL Study 1 [54]): HIV-1 subtype-B-infected adults screened across 410 consensus clade-B OLPs, providing 64 informative HLA-typed donors across 316 informative OLPs (20, 224 pairs, 1, 545 positive responses; two-digit entries resolved via 32 ancestral-frequency multiple imputations).
3. **Long-term ART-treated HIV-1 reservoir cohort** [39]: 104 adults living with HIV-1 on suppressive antiretroviral therapy profiled by near-full-length individual proviral sequencing (6, 077 proviral amplicons, 366 genome-intact proviruses; 93 donors with complete HLA/KIR immunogenetics and 42 donors with multiparameter peripheral NK flow cytometry).
4. **EBV**^+^ **lymphoma, PTLD, infectious mononucleosis, and lung-transplant HCMV cohorts** [41, 42, 59]: published human case–control series comprising EBV^+^ classical Hodgkin lymphoma (*n* = 25) and EBV^+^ non-Hodgkin lymphoma (*n* = 38) compared against asymptomatic (*n* = 96) and symptomatic (*n* = 96) EBV reactivation controls; post-transplant lymphoproliferative disorder (*n* = 36 cases versus *n* = 144 PTLD-free recipients); adolescent/adult (*n* = 412, ages 15–35) and pediatric (*n* = 166) symptomatic infectious mononucleosis compared against the same EBV-seropositive controls without IM history (*n* = 206; separate from 412 general healthy controls); and lung-transplant recipients stratified by high (*n* = 68) versus no or low (*n* = 69) HCMV viremia.
5. **UK Biobank multiple sclerosis cohort** [43]: *N* = 487, 144 participants (2, 491 diagnosed multiple sclerosis cases and 3, 855 hospitalized/self-reported IM cases) evaluated across crude HLA-E*01 genotype tables and 20 Cox proportional-hazards interaction strata defined by HLA-E*01:01 allele dosage (1 versus 2 copies), HLA-DRB1*15:01 zygosity and time-split follow-up age (≤ 30 versus > 30 years), and HLA-A*02:01 carriage.

### Method details

#### Ternary receptor–pHLA structural curation and HLA allotype verification

We queried RCSB PDB (snapshot December 5, 2026) and TCR3d 2.0 [56] across human MHC class I receptor families, screening 577 candidate depositions to retain X-ray crystal and cryo-EM biological assemblies resolved at ≤ 3.5 Å. Retained complexes required a human HLA-A, HLA-B, HLA-C, or HLA-E heavy chain, *β*_2_-microglobulin (*β*_2_m), a canonical peptide of length *L ∈* {8, 9, 10, 11}, and a human *αβ*/*γδ* TCR, KIR2DL/2DS, KIR3DL1, or CD94/NKG2 receptor making direct heavy-atom contact (≤ 4.5 Å) with pHLA. Single-chain pHLA constructs, mouse MHC molecules, soluble TCR-mimic antibodies, leukocyte immunoglobulin-like receptor B1 (**LILRB1**) complexes binding the *α*_3_/*β*_2_m stalk, and incomplete peptide backbones were cataloged and excluded from primary nonamer summaries (Supplementary Materials, Note S1). HLA allotype labels were restricted strictly to the MHC heavy-chain entity rather than receptor chain names, preventing TCR clone labels such as A6c134 in PDB 4FTV from misassigning HLA-A*02:01 to HLA-C. All heavy chains were cross-verified at polymorphic coordinate positions against international ImMunoGeneTics/HLA (**IMGT/HLA**) reference sequences to flag engineered constructs and source-label conflicts (Arg107 in 2ESV; Asp114 in 2YPL). When multiple asymmetric-unit copies represented the same physical receptor–pHLA state within a deposition, the highest-contact complete copy served as the primary representative, with equal-copy averaging verified across all 92 multi-copy depositions (Figure S1C).

#### Atomic buried surface area and sub-peptide positional partitioning

For each ternary assembly *s* using Gemmi [75] and Shrake–Rupley numerical surface integration [76] (1.4 Å water probe radius, 100 spherical points per heavy atom, rigid bound pHLA coordinates), receptor-induced solvent-accessible surface burial on component *u ∈* {pep, HLA, *p*_1_, …, *p*_*L*_} was computed as ΔSASA_*s*_(*u*) = SASA_pHLA,*s*_(*u*) − SASA_ternary,*s*_(*u*), defining ligand-side peptide burial share

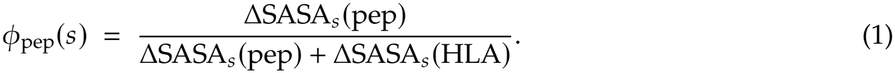

For heavy-atom receptor contacts *C*_*s*_(*p*) =Σ _*a∈*Atoms(*p*)_ Σ_*b∈*Atoms(rec)_ **1**{*∥***r**_*a*_ − **r**_*b*_ *∥*_2_ ≤ 4.0 Å} at nonamer position *p ∈* {1, …, 9} (with 4.5 Å heavy-atom, 3.5 Å N/O polar-bridge, and ΔSASA_*s*_(*p*) shares computed identically), state-normalized profiles 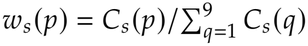 were averaged first within each receptor-family × two-field parental HLA cluster *k* = (*r, a*) *∈ K*_*r*_ and then across clusters with equal weight:

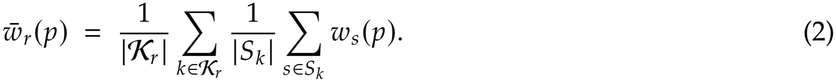

From *w*_*s*_(*p*) and 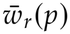, we evaluated central TCR-contact core share 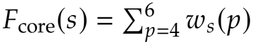, C-terminal NK gate share 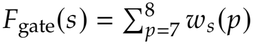, positional centroid 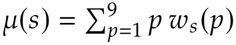, base-2 Jensen–Shannon divergence 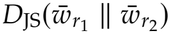 positional collision overlap 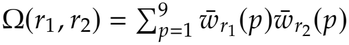 (whose expectation under uniform nonamer profiles is 1/9), and ℓ_2_-normalized cosine similarity 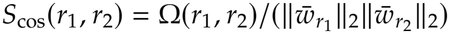. For canonical 8–11-mers of length *L*, end-anchored alignment mapped P1–P3 to indices {1, 2, 3}, central core to {4, …, *L* − 3}, C-terminal gate to {*L* − 2, *L* − 1}, and C-anchor to {*L*}.

#### Fixed-quota mono-allelic mass-spectrometry immunopeptidome specificity

Unmodified canonical human 9-mer peptides were extracted from Sarkizova et al. [52] mono-allelic sheets (105, 555 primary spectrum-search peptide–allele memberships across 92 classical alleles, alongside predictor-free tryptic and contaminant filtering [103, 568 memberships] and intersection with Sarkizova Supplementary Table 1e [100, 451 memberships]) and from independent mono-allelic IEDB/PRIDE studies [51, 53, 57, 58, 60] after excluding shared multi-allele lines unless HLA-E transfection was experimentally isolated. For every allele *a* with *N*_*a*_ ≥ *Q* unique 9-mers (*Q* = 500 primary; *Q ∈* {200, 500, 1, 000} sensitivity), we drew *B* = 200 uniform without-replacement subsets 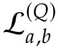 of exact size *Q* and computed per-site KL specificity in bits:

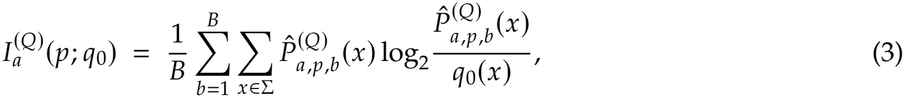

where *q*_0_(*x*) is the reviewed human Swiss-Prot 20-amino-acid background (with 19-amino-acid cysteine-conditioned proteome, pooled study eluate, uniform 20-letter, 6-class physicochemical, and Miller–Madow bias-corrected estimators evaluated in parallel). Total specificity 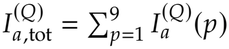 was partitioned into regional shares 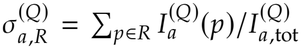 across primary anchors *R* = {2, 9}, auxiliary positions {1, 3}, central TCR-contact core {4, 5, 6}, and NK gate {7, 8}.

#### Combinatorial KIR panel projections and HLA-E yeast-display selectivity

Experimental P7×P8 grids for KIR2DL1/2/3 and KIR2DS1/4 (9 × 361 = 3, 249 cysteine-free cells [23]) and experimentally measured KIR3DL1 strong-inhibition cells (0%–25% parental degranulation: 92 cells on HLA-B*57:01 and 103 on HLA-A*24:02 [26], cross-checked against arrays in AlShafey et al. [28]) were projected onto each mono-allelic MS repertoire’s empirical P7–P8 distribution 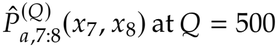. Let ℳ_*m*_ denote measured P7×P8 cells with binary call *B*_*m*_(*x*_7_, *x*_8_) *∈* {0, 1} and repertoire coverage 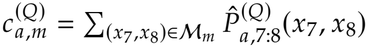. Conditional projected compatibility 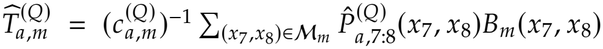 was compared against the human proteome product baseline *q*_0_(*x*_7_)*q*_0_(*x*_8_) and the exact within-allele marginal product 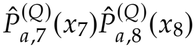. Partial-identification bounds over unmeasured cells were computed via 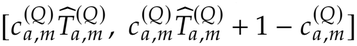[62].

For HLA-E*01:03 yeast-display libraries [31], canonical 9-mer and 10-mer sequencing reads were parsed across unselected R0 and Rounds 1–4. Position-specific KL divergence of each selection library relative to Jeffreys-smoothed (+0.5 pseudocount per residue per position) unselected R0 was evaluated across *B* = 200 uniform without-replacement draws of *Q* = 500 and *Q* = 1, 000 unique selected 9-mers, full unique libraries, and read-count-weighted empirical distributions.

### Statistical analysis

Structural contrasts between NK receptor families and TCRs used exact enumeration when 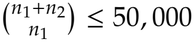 and 4, 000-draw Monte Carlo cluster-label permutations otherwise, paired with 4, 000-draw hierarchical cluster bootstraps (resampling receptor × HLA clusters with replacement, then states within clusters) and exact two-sided sign-flip tests across paired parental HLA allotypes. Immunopeptidome and KIR-projection group comparisons used 10, 000-draw two-sided allele-label permutations, exact sign-flip tests on paired allele differences, and 5, 000-draw allele bootstraps. Round-3 HLA-E C3 versus A3 inference used 5, 000 whole-sequence stratified bootstrap resamples (preserving paired draws among the 2, 025 shared A3 ∩ C3 sequences), 10, 000 permutations of exclusive sequence labels, and exact two-sided sign-flip tests across the nine peptide positions (2/2^9^ = 0.00391 when all nine positions agree in sign).

In HIV-1 OLP ELISpot cohorts, MHCflurry 2.2.0 [77] presentation scores were calibrated on a frozen 2,400-peptide reference panel to assign an identical 24-call budget per four-digit HLA-A, HLA-B, and HLA-C allele. Binary reactivity *R*_*i,j*_ *∈* {0, 1} for donor *i* and OLP *j* was modeled via two-way fixed-effects logistic regression ln 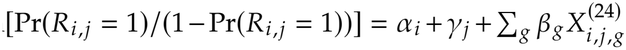, where 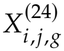 counts donor *i*’s MHCflurry top-1% (24-call budget) predicted-binder alleles in HLA group *g* for OLP *j*, with Cameron–Gelbach–Miller two-way donor-and-peptide cluster-robust covariance [78] (combining 32 multiple imputations via Rubin’s rules in Frahm). Intact proviral reservoir regressions in Tan et al. [39] used ordinary least squares on log_10_ proviral copies per 10^6^ CD4^+^ T cells (*n* = 104) and Spearman rank correlations with 5, 000-resample bootstrap intervals (*n* = 42). Case–control tables in Vietzen et al. and UK Biobank used exact Fisher two-sided *p*-values and conditional maximum-likelihood odds ratios with exact Cornfield/Fisher intervals. UK Biobank hazard-ratio synergy was quantified via RERI_HR_ = HR_11_ − HR_10_ − HR_01_ + 1, attributable proportion AP = RERI_HR_/HR_11_, and multiplicative ratio HR_11_/(HR_10_HR_01_). Multiple-testing adjustments across pre-specified hypothesis families used the Benjamini–Hochberg false discovery rate (*q*-values).

## Supplementary Materials

Notes S1–S3, Figs. S1–S3, and Tables S1–S6.

## Acknowledgments and funding

We thank the investigators, consortia, and study participants who generated and shared open structural, mass-spectrometric, receptor-screening, and clinical datasets through the RCSB Protein Data Bank, the Immune Epitope Database, the Los Alamos National Laboratory HIV Molecular Immunology Database, the UK Biobank resource, and published source-data archives. Elements of this paper were supported by National Institutes of Health grants P50GM115305, R01HG010863, R01AI152183, R21AI139021, U01AI154659, and U54AI205728, and by institutional funds from the Department of Biostatistics, Vanderbilt University Medical Center and Murdoch University. E.J.P. receives current primary funding from R21AI139021, U54AI205728, and the LEO Foundation. S.A.M. is supported by National Institutes of Health grants 1R21AI203182-01, 2P30AI110527 (Tennessee Center for AIDS Research), 1P01HL174442-01A1, 1U54AG089326 (Vanderbilt-coordinated human Virome Collaborative Center, V2C2), 1U24OD035523 (ECHO Laboratory Core at Vanderbilt), and 2R01AI077505.

## Author contributions

Conceptualization: A.A., E.J.P., S.A.M. Methodology and mathematical formulation: A.A. Software, formal analysis, and visualization: A.A. Immunological and clinical interpretation: A.A., E.J.P., S.A.M. Writing—original draft: A.A. Writing—review & editing: A.A., E.J.P., S.A.M.

## Data and materials availability

All ternary crystal and cryo-EM coordinates, mono-allelic mass-spectrometry immunopeptidome tables, combinatorial KIR P7×P8 receptor panels, HLA-E yeast-display sequencing counts, HIV-1 ELISpot and intact proviral reservoir cohorts, and EBV/transplant/UK Biobank summary datasets are publicly available from the repositories and publications cataloged in Table S6. Original Python analysis modules, unit and falsification tests, compact derived summary tables, and the sequential six-report R Markdown walkthrough suite verifying every reported statistic and generating exploratory displays are publicly available at https://github.com/AsiaeeLab/keystone-nk-pincer. This study did not generate new wet-laboratory reagents, cell lines, or biological materials.

## Declaration of generative AI and AI-assisted technologies

During the preparation of this work, the authors used Gemini (Google) and Codex (OpenAI) in order to assist with code debugging, data visualization, and manuscript editing. After using these tools, the authors reviewed and edited the content as needed and take full responsibility for the content of the publication.

