## Supplementary Materials (Notes S1-S3, Figures S1-S3, Tables S1-S6) for "Organizing principles of shared antigen recognition by T cell and natural killer cell receptors"

**3 Note S3: Multi-Weighting HLA-E Library Inference and Clinical Cohort Provenance 2**

---

#### 1 Note S1: Structural Atlas Adjudication, Overlap Geometry, and Matched-Domain Sensitivities

##### 1.1 Positional collision overlap versus $\ell_2$-normalized cosine similarity

Let $\bar{w}_r = (\bar{w}_r(1), \ldots, \bar{w}_r(9)) \in \Delta^8$ denote the cluster-equalized nonamer contact-share vector of receptor family $r$, satisfying $\bar{w}_r(p) \geq 0$ and $\sum_{p=1}^{9} \bar{w}_r(p) = 1$. Because $\Delta^8$ is normalized in $\ell_1$ rather than $\ell_2$, two complementary inner-product summaries characterize cross-receptor spatial overlap:

**Proposition 1.1** (Simplex collision overlap and $\ell_2$ cosine bounds)**.** *For any two nonamer contact-share vectors* $\bar{w}_{r_1}, \bar{w}_{r_2} \in \Delta^8$ *with non-zero* $\ell_2$ *norms, the positional collision overlap* $\Omega(r_1, r_2) = \sum_{p=1}^{9} \bar{w}_{r_1}(p)\bar{w}_{r_2}(p)$ *equals the probability that independent random contacts drawn from* $\bar{w}_{r_1}$ *and* $\bar{w}_{r_2}$ *hit the same peptide position, satisfies* $0 \leq \Omega(r_1, r_2) \leq S_{\cos}(r_1, r_2) \leq 1$ *where* $S_{\cos}(r_1, r_2) = \Omega(r_1, r_2)/(\|\bar{w}_{r_1}\|_2 \|\bar{w}_{r_2}\|_2)$*, and takes the baseline value* $\Omega = 1/9 \approx 0.111$ *whenever either receptor has a flat uniform profile.*

*Proof.* Since $0 \leq \bar{w}_r(p) \leq 1$ and $\sum_{p=1}^{9} \bar{w}_r(p) = 1$, we have $\|\bar{w}_r\|_2^2 = \sum_{p=1}^{9} \bar{w}_r(p)^2 \leq \sum_{p=1}^{9} \bar{w}_r(p) = 1$, so $\|\bar{w}_{r_1}\|_2 \|\bar{w}_{r_2}\|_2 \leq 1$ and therefore $\Omega(r_1, r_2) \leq S_{\cos}(r_1, r_2) \leq 1$ by Cauchy–Schwarz. If $\bar{w}_{r_1}(p) = 1/9$ for all $p$, then $\Omega(r_1, r_2) = \frac{1}{9} \sum_{p=1}^{9} \bar{w}_{r_2}(p) = 1/9$. □

Empirically on 4.0 Å nonamer contacts, KIR2D versus TCR yields $\Omega = 0.146$ (95% CI 0.116–0.182) and $S_{\cos} = 0.443$ (0.316–0.554), whereas KIR3DL1 versus TCR yields $\Omega = 0.158$ (0.121–0.197) and $S_{\cos} = 0.472$ (0.310–0.600; Table S1).

##### 1.2 Coordinate-level HLA construct verification and copy-weighting robustness

Screening 577 RCSB PDB candidates yielded 273 contact-verified ternary depositions representing 267 physical states, of which 263 complete canonical depositions yielded 257 complete physical states (181 two-field HLA-resolved complete states, including 127 nonamers; Figure S1A). Coordinate-level sequence inspection against IMGT/HLA reference heavy chains resolved three classes of metadata pitfalls: (i) receptor-chain nomenclature collisions (such as TCR clone A6c134 on HLA-A*02:01 in 4FTV), (ii) HLA-E

Arg107 versus Gly107 coordinate ambiguities (2ESV carries Arg107 matching HLA-E*01:01 despite source text naming E*01:01/01:03), and (iii) engineered or B*57:01/B*57:03 mismatch constructs (2YPL carries Asp114 matching B*57:01 rather than B*57:03; Tano-Menka groove point mutants in B*57:01 are tracked explicitly as engineered variants [1]). Across all distance/burial metrics, ligand origins, shared parental alleles, exact 182-residue $\alpha_1\alpha_2$ sequence-identical domains, equal-copy asymmetric-unit averaging (+60.292 versus +60.264 pp across 4 shared parents), and HLA-E resolution checks (3CDG at 3.4 Å versus 3CII at 4.41 Å over mature span 2–182), C-terminal P7–P8 enrichment in NK receptors remained invariant (Figure S1B–D and Table S1).

### 2 Note S2: Fixed-Quota Immunopeptidome Controls, Reference Sensitivity, and Assay Support

#### 2.1 Controlling sampling-depth bias in KL divergence and Gate-minus-Core sensitivity

Under multinomial sampling of $N_a$ peptides over an alphabet of size $|\Sigma|$, plug-in KL divergence $\sum_{x \in \Sigma} \hat{P}_a(x) \log_2(\hat{P}_a(x)/q_0(x))$ incurs positive first-order bias $(|\Sigma|-1)/(2N_a \ln 2)$, which equals +0.0685 bits/site at $N_a = 200$ versus +0.0069 bits/site at $N_a = 2,000$ for $|\Sigma| = 20$. Evaluating every eligible allele at an identical without-replacement quota $Q = 500$ controls sampling-depth differences across HLA-A, HLA-B, and HLA-C, and applying the Miller–Madow sensitivity correction $(\hat{m}_{a,p} - 1)/(2Q \ln 2)$ leaves the HLA-C − HLA-A/B P7–P8 gate-share contrast essentially unchanged (+2.55 pp versus +2.49 pp primary; Figure S2A,B and Table S2). Similarly, conditioning on the 19 non-cysteine amino acids to account for unalkylated LC-MS/MS cysteine under-detection yields +2.58 pp. By contrast, when all 83 classical alleles are pooled without locus stratification, Gate − Core specificity (+0.0497 bits/site under 20-AA proteome reference) attenuates to +0.0163 bits/site ($p = 0.281$) against pooled eluted MS frequencies, flips sign to −0.0222 bits/site ($p = 0.092$) under 6-class physicochemical grouping, and spans zero in Pyke K562 (+0.0220 bits/site, $p = 0.190$; Table S2). Thus, primary anchor dominance (Anchor − Core ≈ +2.0 bits/site) and HLA-C P7–P8 specialization (HLA-C > HLA-A/B) represent the invariant immunopeptidomic laws.

### 3 Note S3: Multi-Weighting HLA-E Library Inference and Clinical Cohort Provenance

Across all seven weighting and alphabet specifications in Table S4, Round-3 CD94/NKG2C selection (‘C3‘) maintains significantly greater positional KL divergence from R0 than CD94/NKG2A (‘A3‘), with C3/A3 ratios spanning 2.069 ($Q = 500$), 2.136 ($Q = 1,000$), 2.244 (full unique library), 2.236 (Miller–Madow), 2.093 (19-AA cysteine-free), 2.391 (6-class), and 1.413 (empirical read-count weighting; Figure S3A,B). In Round-4 branch-switch selections (Figure S3C), switching receptor pressure in Round 4 (‘AC4‘ and ‘CA4‘) shifted unique-sequence and read-mass overlap toward the heterologous Round-4 arm (‘AA4‘ versus ‘AC4‘ Jaccard 18.9%, read-mass overlap 33.5%; ‘CA4‘ versus ‘CC4‘ Jaccard 17.4%, read-mass overlap 47.4%). Finally, in clinical count extraction from Vietzen et al. [2], adult symptomatic IM ($n = 412$) explicitly reported 308 HLA-E*01:01/*01:01 and 85 HLA-E*01:01/*01:03 carriers, uniquely determining the $412 - 308 - 85 = 19$ HLA-E*01:03/*01:03 carriers despite a rounded percentage typo in the original figure legend; exact conditional odds ratios were verified across both adult and pediatric IM cohorts.

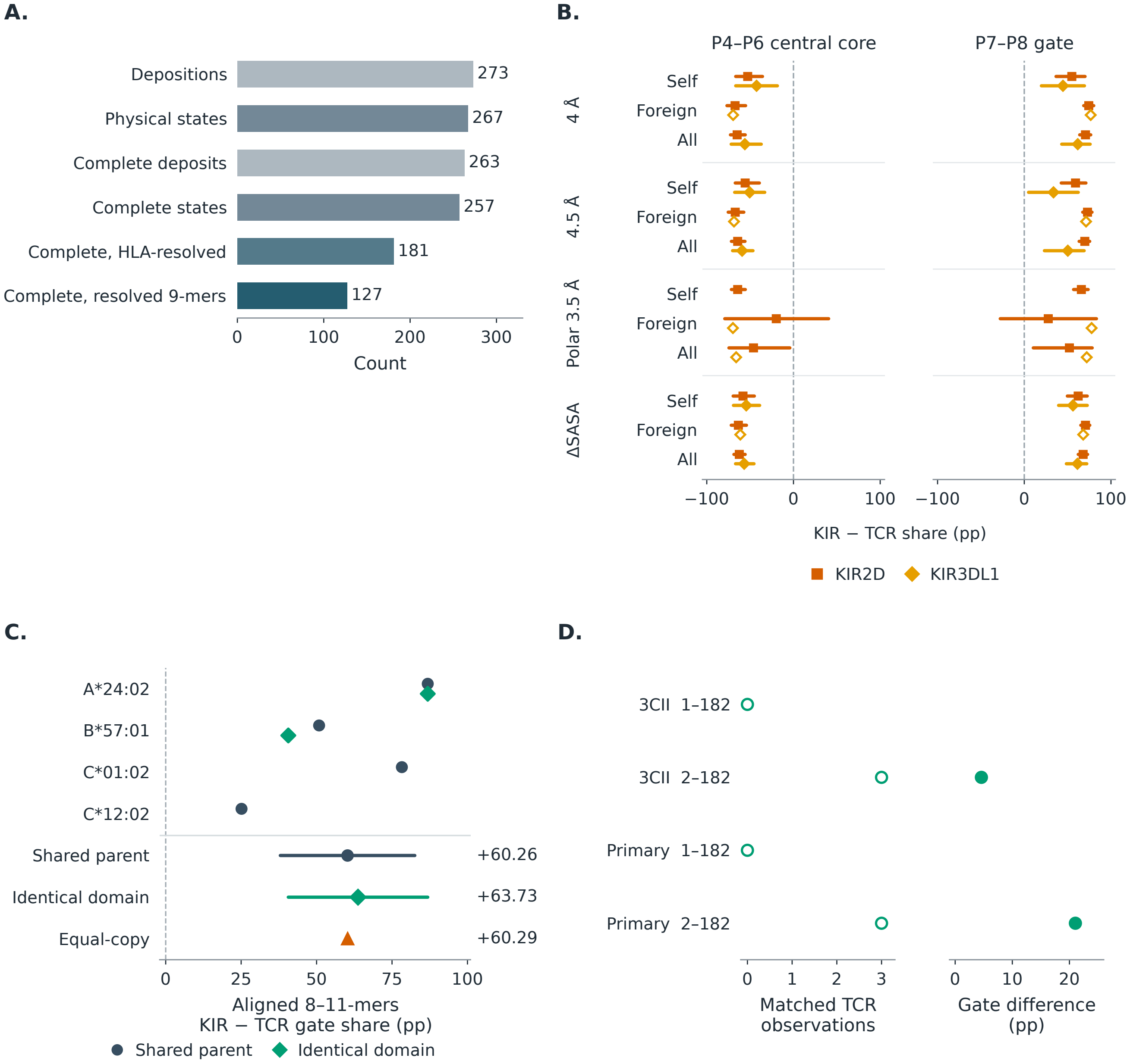

Figure S1. **Structural atlas completeness, metric/origin invariance, matched-domain pairing, and HLA-E coordinate span controls.** **A.** Attrition and completeness counts across the 273 ternary depositions (267 physical states, 257 complete canonical states, and 181 two-field HLA-resolved complete states). **B.** Nonamer KIR − TCR share differences (bars show 95% cluster-bootstrap confidence intervals; open symbols indicate descriptive single-cluster estimates) at the central TCR-contact core (P4–P6) and C-terminal gate (P7–P8) stratified by ligand origin (all, human self, and foreign non-human) across 4.0 Å contacts, 4.5 Å contacts, 3.5 Å polar bridges, and ΔSASA burial. **C.** End-aligned 8–11-mer P7–P8 contact-share differences across sequence-verified shared parental HLA allotypes (4 pairs, +60.26 pp primary vs. +60.29 pp equal-copy averaging) and exact 182-residue sequence-identical $\alpha_1\alpha_2$ domains (2 pairs, +63.73 pp). **D.** HLA-E heavy-chain coordinate span support and matched P7–P8 gate differences comparing 3CDG (3.4 Å) and 3CII (4.41 Å) against mature residues 2–182 TCR–HLA-E states. Related to Figure 1 and Table S1.

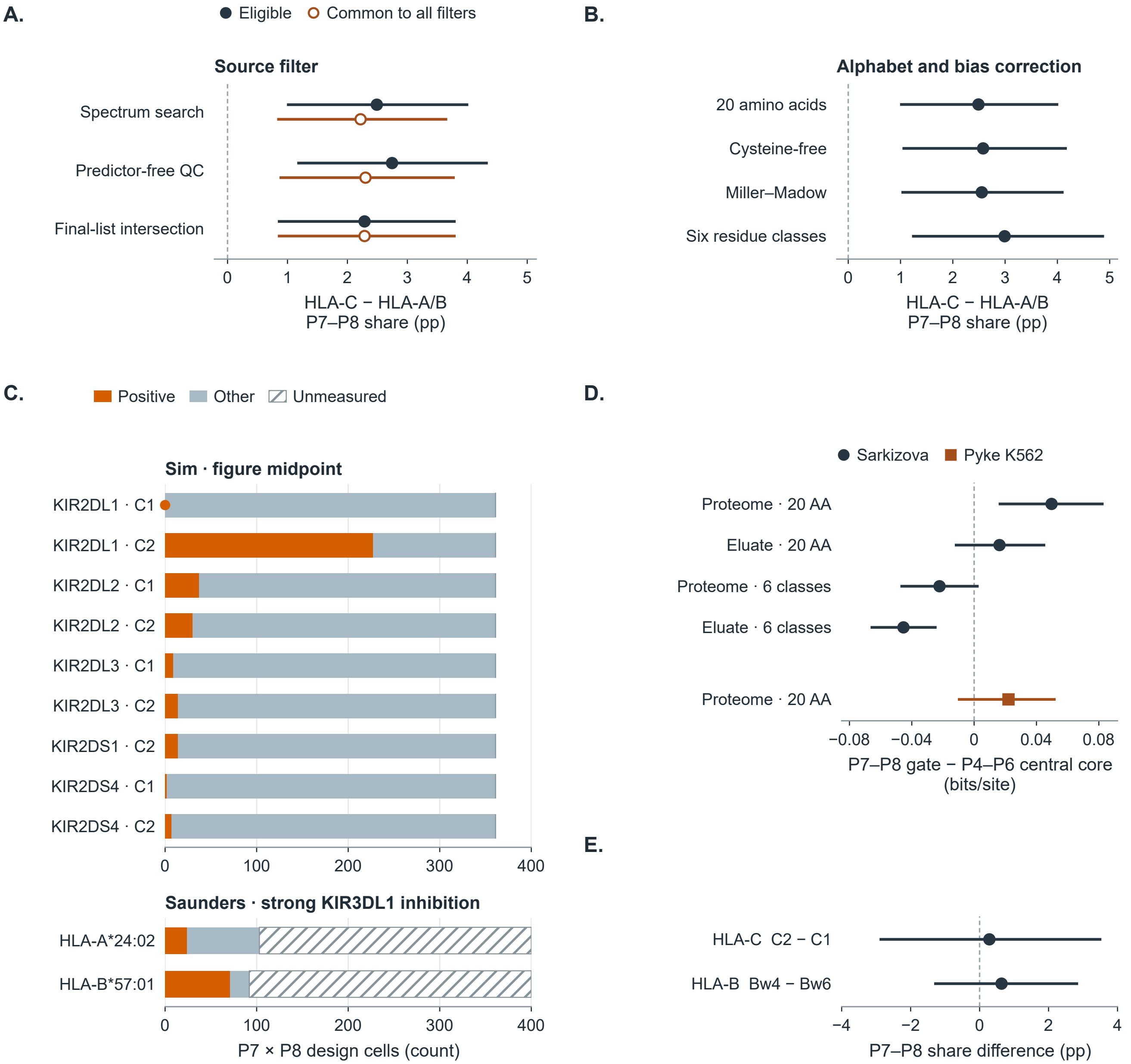

Figure S2. **Mono-allelic MS source-filter, alphabet, and bias-correction controls alongside combinatorial KIR panel measurement support.** **A.** HLA-C – HLA-A/B P7–P8 gate specificity share (± 95% confidence intervals, $Q = 500$) across primary spectrum-search (83 alleles), predictor-free contaminant QC (82 alleles), and Sarkizova final-list intersection (80 alleles) on both all-eligible and common-80-allele panels. **B.** Robustness of the HLA-C – HLA-A/B P7–P8 share contrast across 20-residue proteome, 19-residue cysteine-conditioned, Miller–Madow bias-corrected, and 6-class physicochemical estimators. **C.** Experimental cell-level support across all 11 combinatorial P7×P8 KIR panels (361/361 measured cells in each of the 9 Sim KIR2D panels; 92/400 and 103/400 measured cells with 605 quarantined author-predicted cells in the 2 Saunders KIR3DL1 panels). **D.** Pooled classical Gate – Core specificity differences across background and alphabet models in Sarkizova and Pyke K562 cohorts. **E.** Within-locus HLA-C C2 – C1 and HLA-B Bw4 – Bw6 P7–P8 gate-share null checks. Related to Figures 2–3 and Tables S2–S3.

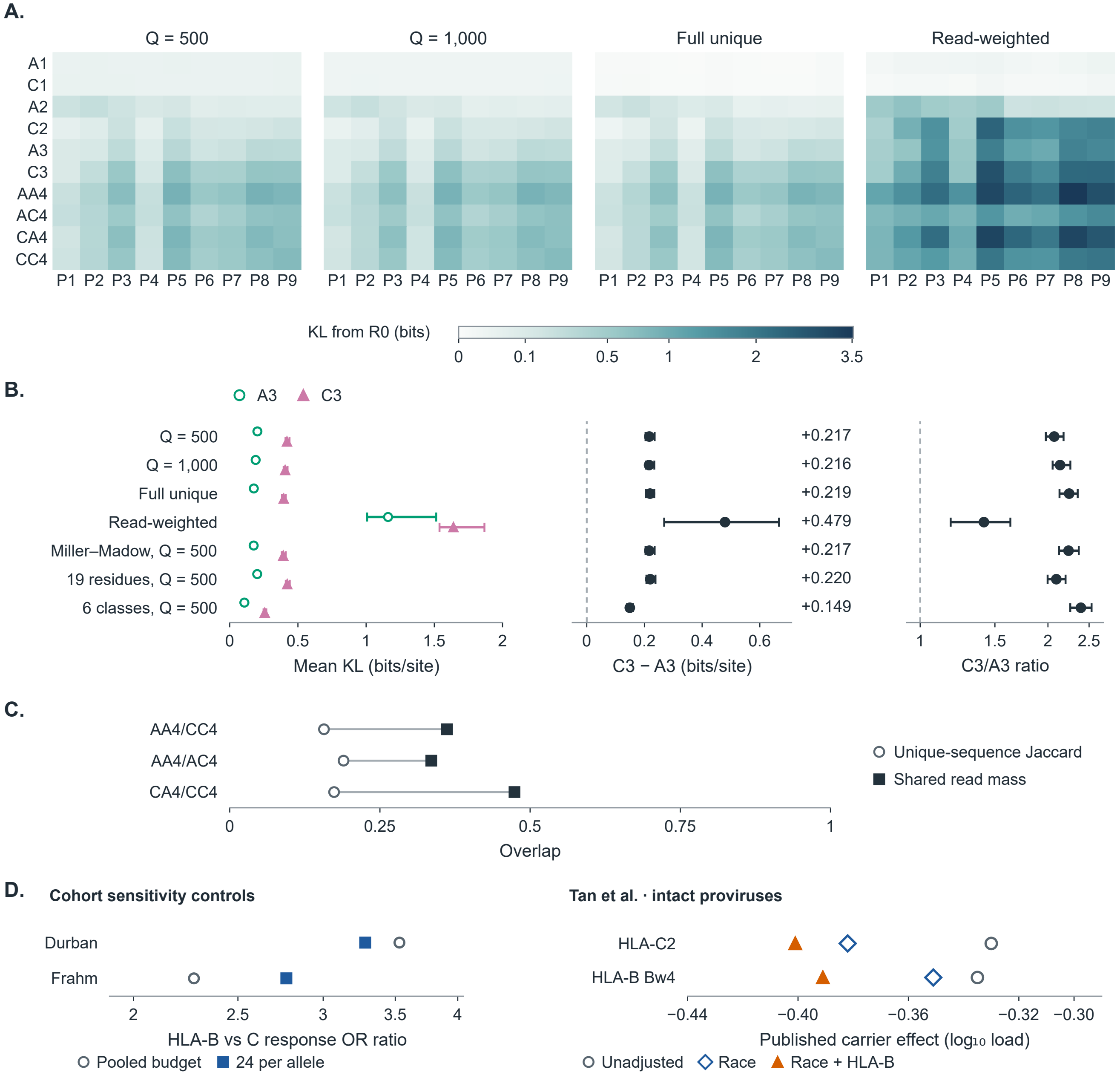

**Figure S3. Multi-weighting HLA-E yeast-display positional KL heatmaps, seven-estimator NKG2C/NKG2A inference, Round-4 crossover, and clinical cohort controls.** **A.** Positional KL divergence heatmaps (P1–P9 across all 10 selection libraries A1–CC4 relative to R0) under $Q = 500$, $Q = 1,000$, full unique-sequence, and read-count-weighted estimators. **B.** Aligned seven-weighting comparison showing A3 and C3 mean bits/site (left), C3 − A3 difference (middle, zero dashed line), and C3/A3 ratio (right, unity dashed line; 95% stratified sequence-bootstrap confidence intervals). **C.** Round-4 homologous and receptor-switched overlap (‘AA4/CC4‘, ‘AA4/AC4‘, ‘CA4/CC4‘). **D.** Sensitivity controls across HIV-1 $CD8^+$ ELISpot model specifications and covariate-adjusted ART reservoir regressions. Related to Figures 4–6 and Tables S4–S5.

**Table S1. Atomic receptor–pHLA interface burial and sub-peptide positional partitioning across receptor families, shared parental HLA alleles, and ligand origins.** Primary cluster-weighted estimates weight each receptor-family × two-field parental HLA cluster equally across complete canonical states ($\leq 3.5$ Å). Positional collision overlap $\Omega(r_1, r_2) = \sum_{p=1}^{9} \bar{w}_{r_1}(p)\bar{w}_{r_2}(p)$ has uniform baseline $1/9 \approx 0.111$, whereas $\ell_2$-normalized cosine similarity $S_{\cos}(r_1, r_2) = \Omega(r_1, r_2)/(\|\bar{w}_{r_1}\|_2\|\bar{w}_{r_2}\|_2)$ spans $[0, 1]$. Contact-share rows exclude zero-contact profiles (100 TCR, 15 KIR2D, and 7 KIR3DL1 states). Related to Fig. 1 and Fig. S1.

| Structural contrast or stratum | Metric / frame | States (clusters) | Estimate | 95% CI | $p$-value | BH $q$ |
| --- | --- | --- | --- | --- | --- | --- |
| TCR ligand-side peptide burial $\phi_{pep}$ | ΔSASA, 9-mer | 107 (20) | 27.8% | 24.4% to 31.1% | — | — |
| KIR2D ligand-side peptide burial $\phi_{pep}$ | ΔSASA, 9-mer | 16 (7) | 9.4% | 6.5% to 12.2% | — | — |
| KIR3DL1 ligand-side peptide burial $\phi_{pep}$ | ΔSASA, 9-mer | 7 (3) | 6.9% | 4.3% to 11.0% | — | — |
| CD94/NKG2A peptide burial $\phi_{pep}$ (3CDG) | ΔSASA, 9-mer | 1 (1) | 18.6% | — | — | — |
| Within-allele KIR − TCR $\phi_{pep}$ (6 verified parents) | ΔSASA, 8–11-mer | 32 (6 pairs) | −20.40 pp | −25.92 to −14.72 | 0.03125 | 0.0625 |
| Within-allele KIR − TCR $\phi_{pep}$ (7 parents incl. 2YPL) | ΔSASA, 8–11-mer | 34 (7 pairs) | −23.14 pp | −30.40 to −16.68 | 0.01563 | 0.03125 |
| Exact 182-aa sequence-identical domains (3 alleles) | ΔSASA, 8–11-mer | 20 (3 pairs) | −26.38 pp | −31.21 to −21.80 | 0.250 | 0.250 |
| KIR2D − TCR at P7–P8 gate (all origins) | 4 Å share, 9-mer | 15 vs. 100 (6, 18) | +70.6 pp | +63.9 to +76.7 | 0.000250 | 0.000972 |
| KIR2D − TCR at P4–P6 central core (all origins) | 4 Å share, 9-mer | 15 vs. 100 (6, 18) | −65.0 pp | −72.7 to −55.7 | 0.000250 | 0.000972 |
| KIR3DL1 − TCR at P7–P8 gate (all origins) | 4 Å share, 9-mer | 7 vs. 100 (3, 18) | +61.7 pp | +43.2 to +76.0 | 0.00150 | 0.00202 |
| KIR3DL1 − TCR at P4–P6 central core (all origins) | 4 Å share, 9-mer | 7 vs. 100 (3, 18) | −56.1 pp | −71.8 to −37.2 | 0.00301 | 0.00376 |
| KIR2D − TCR at P7–P8 gate (human self) | 4 Å share, 9-mer | 6 vs. 35 (3, 5) | +54.8 pp | +36.6 to +70.1 | 0.0357 | 0.114 |
| KIR2D − TCR at P7–P8 gate (non-human) | 4 Å share, 9-mer | 4 vs. 46 (2, 12) | +74.4 pp | +68.6 to +80.1 | 0.0220 | 0.0338 |
| KIR2D vs. TCR centroid shift $\Delta\mu$ | 4 Å share, 9-mer | 6 vs. 18 clusters | +2.12 pos | +1.76 to +2.44 | 0.000250 | 0.000972 |
| KIR2D vs. TCR Jensen–Shannon $D_{JS}$ | 4 Å share, 9-mer | 6 vs. 18 clusters | 0.496 bits | 0.438 to 0.591 | 0.000250 | 0.000972 |
| KIR2D vs. TCR collision overlap $\Omega$ | 4 Å share, 9-mer | 6 vs. 18 clusters | 0.146 | 0.116 to 0.182 | 0.000750 | 0.00175 |
| KIR2D vs. TCR cosine similarity $S_{\cos}$ | 4 Å share, 9-mer | 6 vs. 18 clusters | 0.443 | 0.316 to 0.554 | 0.000250 | 0.000833 |
| KIR3DL1 vs. TCR collision overlap $\Omega$ | 4 Å share, 9-mer | 3 vs. 18 clusters | 0.158 | 0.121 to 0.197 | 0.0797 | 0.0797 |
| KIR3DL1 vs. TCR cosine similarity $S_{\cos}$ | 4 Å share, 9-mer | 3 vs. 18 clusters | 0.472 | 0.310 to 0.600 | 0.00150 | 0.00175 |

**Table S2. Fixed-quota mono-allelic mass-spectrometry immunopeptidome specificity across HLA epitope groups and sensitivity controls.** Regional specificity shares ($\sigma_{a,R}^{(Q)}$) are evaluated at $Q = 500$ uniform without-replacement unmodified human 9-mers per allele ($Q = 200$ for TAP-deficient HLA-E*01:03) against the 20-amino-acid human proteome reference, followed by source-filter, alphabet, Miller–Madow, and Gate-minus-Core sensitivities. Related to Fig. 2 and Fig. S2.

| HLA group or sensitivity contrast | Alleles ($n$) | Anchor | Aux. | Core | Gate | Contrast / $p$-value |
|---|---:|---:|---:|---:|---:|---|
| HLA-A Bw4 (Sarkizova, $Q = 500$) | 4 | 66.6% | 14.0% | 11.1% | 8.3% | 5.55 bits anchor |
| HLA-A non-Bw4 (Sarkizova, $Q = 500$) | 24 | 55.0% | 20.8% | 15.2% | 9.1% | 4.21 bits anchor |
| HLA-B Bw4-80I (Sarkizova, $Q = 500$) | 9 | 64.8% | 16.8% | 9.0% | 9.5% | 5.08 bits anchor |
| HLA-B Bw4-80T (Sarkizova, $Q = 500$) | 5 | 61.5% | 16.7% | 12.9% | 8.9% | 4.74 bits anchor |
| HLA-B Bw6 (Sarkizova, $Q = 500$) | 19 | 67.2% | 14.6% | 9.6% | 8.6% | 5.37 bits anchor |
| HLA-B C1 recombinant (B*46:01, $Q = 500$) | 1 | 48.8% | 22.5% | 13.9% | 14.9% | Natural B/C hybrid |
| HLA-C Group C1 (Sarkizova, $Q = 500$) | 14 | 51.0% | 23.3% | 14.3% | 11.4% | 0.84 bits gate |
| HLA-C Group C2 (Sarkizova, $Q = 500$) | 7 | 45.6% | 28.9% | 13.8% | 11.7% | 0.92 bits gate |
| HLA-E*01:03 TAP-deficient (Lampen, $Q = 200$) | 1 | 50.5% | 16.5% | 23.9% | 9.1% | 3.22 bits anchor |
| Anchor − Core (Sarkizova, 20-AA proteome) | 83 | — | — | — | +1.946 b/site | $p = 0.0001$ ($q = 0.00024$) |
| Anchor − Core (Pyke K562, 20-AA proteome) | 25 | — | — | — | +2.019 b/site | $p = 0.0001$ ($q = 0.00040$) |
| HLA-C − HLA-A/B gate share (primary) | 21 vs. 62 | — | — | — | +2.49 pp | $p = 0.0021$ ($q = 0.0084$) |
| HLA-C − HLA-A/B absolute P7+P8 bits | 21 vs. 62 | — | — | — | +0.160 bits | $p = 0.0073$ |
| HLA-C − HLA-A/B gate share (predictor-free QC) | 21 vs. 61 | — | — | — | +2.74 pp | $p = 0.0001$ |
| HLA-C − HLA-A/B gate share (final list) | 20 vs. 60 | — | — | — | +2.29 pp | $p = 0.0027$ |
| HLA-C − HLA-A/B gate share (19-AA Cys-free) | 21 vs. 62 | — | — | — | +2.58 pp | 95% CI 1.04–4.18 |
| HLA-C − HLA-A/B gate share (Miller–Madow) | 21 vs. 62 | — | — | — | +2.55 pp | 95% CI 1.02–4.12 |
| HLA-C − HLA-A/B common 49-allele ($Q = 200/500/1,000$) | 11 vs. 38 | — | — | — | +2.59–2.69 pp | Stable across quotas |
| Pooled Gate − Core (Sarkizova, 20-AA proteome) | 83 | — | — | — | +0.0497 b/site | $p = 0.0053$ (ref-sensitive) |
| Pooled Gate − Core (Sarkizova, 20-AA eluted bg) | 83 | — | — | — | +0.0163 b/site | $p = 0.281$ (null) |
| Pooled Gate − Core (Sarkizova, 6-class proteome) | 83 | — | — | — | −0.0222 b/site | $p = 0.0924$ (sign flip) |
| Pooled Gate − Core (Pyke K562, 20-AA proteome) | 25 | — | — | — | +0.0220 b/site | $p = 0.190$ (null) |

**Table S3. Measured combinatorial P7×P8 KIR selectivity panels ($3,444$ experimental cells), additive variance decomposition, and projections onto human mono-allelic MS repertoires ($Q = 500$).** Saunders KIR3DL1 cells represent experimentally measured strong KIR3DL1 inhibition (0%–25% parental degranulation; 605 author-predicted cells excluded), with assumption-free Manski bounds reported for the transported panel score over uncovered P7×P8 mass. Related to Fig. 3 and Fig. S2.

| Receptor × HLA panel | Cells | Positive | Add. $R^2$ (MI) | MS ($Q = 500$) | Proteome / shuffle comparison |
| --- | ---: | ---: | ---: | --- | --- |
| KIR2DL1 on HLA-C2 (C*05:01) | 361 | 227 (62.9%) | 86.4% (0.274 b) | 63.92% ($n = 7$ C2) | Proteome 63.50% (+0.42 pp, $p = 0.719$) |
| KIR2DL1 on HLA-C1 (C*08:02) | 361 | 0 (0.0%) | 18.1% (0.000 b) | 0.00% ($n = 14$ C1) | Non-cognate specificity control |
| KIR2DL2 on HLA-C1 (C*08:02) | 361 | 37 (10.2%) | 75.9% (0.145 b) | 18.18% ($n = 14$ C1) | Proteome 13.65% (+4.54 pp, $p = 0.0092$); marginal 18.21% ($p = 0.939$) |
| KIR2DL2 on HLA-C2 (C*05:01) | 361 | 30 (8.3%) | 58.7% (0.129 b) | 10.09% ($n = 7$ C2) | Cross-reactive C2 subset |
| KIR2DL3 on HLA-C1 (C*08:02) | 361 | 9 (2.5%) | 69.9% (0.060 b) | 4.00% ($n = 14$ C1) | Continuous +0.034 over proteome ($p = 0.0018$) |
| KIR2DL3 on HLA-C2 (C*05:01) | 361 | 14 (3.9%) | 47.5% (0.082 b) | 3.62% ($n = 7$ C2) | Sparse non-cognate tail |
| KIR2DS1 on HLA-C2 (C*05:01) | 361 | 14 (3.9%) | 50.5% (0.077 b) | 4.65% ($n = 7$ C2) | Proteome 6.33% (−1.67 pp, $p = 0.0156$) |
| KIR2DS4 on HLA-C1 (C*08:02) | 361 | 2 (0.55%) | 23.8% (0.021 b) | 0.02% ($n = 14$ C1) | Proteome 0.10% (−0.08 pp, $p = 0.00024$) |
| KIR2DS4 on HLA-C2 (C*05:01) | 361 | 7 (1.94%) | 39.8% (0.058 b) | 0.63% ($n = 7$ C2) | Proteome 0.55% (+0.08 pp, $p = 0.672$) |
| KIR3DL1 strong inhib. (B*57:01) | 92 | 71 (77.2%) | 70.3% (0.313 b) | 76.8% (49.0% cov.) | Manski bounds [37.6%, 88.6%] |
| KIR3DL1 strong inhib. (A*24:02) | 103 | 24 (23.3%) | 57.9% (0.256 b) | 18.2% (53.9% cov.) | Manski bounds [9.8%, 55.9%] |

**Table S4. Positional sequence constraint of activating CD94/NKG2C (C3) versus inhibitory CD94/NKG2A (A3) in Round-3 HLA-E yeast-display selections across seven inference weightings.** Divergence is measured in bits per peptide position (P1–P9) relative to position-specific unselected R0 baselines, with 5,000 whole-sequence bootstrap resamples (preserving shared $A3 \cap C3$ draws), 10,000 exclusive-label permutations ($p_{\text{perm}}$), and exact two-sided paired sign-flip tests across the nine peptide positions ($p_{\text{pos}}$). Related to Fig. 4 and Fig. S3.

| Inference weighting | NKG2A (A3, bits/site) | NKG2C (C3, bits/site) | C3 − A3 (95% CI) | C3/A3 ratio (95% CI) | $p_{\text{perm}}$ | $p_{\text{pos}}$ |
| --- | --- | --- | --- | --- | --- | --- |
| Unique 9-mers, $Q = 500$ (primary) | 0.203 (0.196–0.212) | 0.420 (0.409–0.438) | +0.217 (0.204–0.235) | 2.069 (1.977–2.177) | 0.00020 | 0.00391 |
| Unique 9-mers, $Q = 1,000$ | 0.190 (0.183–0.198) | 0.406 (0.395–0.424) | +0.216 (0.205–0.234) | 2.136 (2.051–2.259) | 0.00020 | 0.00391 |
| Full unique 9-mer library | 0.176 (0.170–0.185) | 0.396 (0.383–0.411) | +0.219 (0.205–0.234) | 2.244 (2.129–2.350) | 0.00020 | 0.00391 |
| Read-count weighted empirical | 1.161 (1.007–1.514) | 1.640 (1.538–1.867) | +0.479 (0.268–0.667) | 1.413 (1.180–1.631) | 0.00020 | 0.00391 |
| Miller–Madow corrected, $Q = 500$ | 0.175 (0.169–0.185) | 0.392 (0.382–0.411) | +0.217 (0.204–0.235) | 2.236 (2.124–2.364) | 0.00020 | 0.00391 |
| 19-AA cysteine-conditioned, $Q = 500$ | 0.201 (0.195–0.211) | 0.421 (0.411–0.440) | +0.220 (0.207–0.238) | 2.093 (1.996–2.201) | 0.00020 | 0.00781 |
| 6-class physico-chemical, $Q = 500$ | 0.107 (0.103–0.113) | 0.257 (0.248–0.268) | +0.149 (0.140–0.161) | 2.391 (2.257–2.534) | 0.00020 | 0.00781 |

**Table S5. Human antiviral $CD8^+$ T-cell, HIV-1 intact reservoir, and EBV/transplant/multiple sclerosis clinical immunogenetic associations.** HIV-1 OLP models report ratios of call-associated response odds ratios from two-way donor-and-peptide fixed-effects logistic regression at a matched 24-call predicted-binder budget; ART reservoir models report unadjusted carrier slopes in $\log_{10}$ proviruses per $10^6$ $CD4^+$ T cells; EBV/transplant models report exact conditional odds ratios (both adult and pediatric IM compare against the same 206 EBV-seropositive controls without IM history); UK Biobank reports point-estimate ranges across 10 covariate profiles per allele dosage from Nova et al.'s common Cox interaction model (fitted interaction coefficient 0.50, 95% CI 0.27–0.66, $p < 0.001$; $N = 487,144$). Related to Figs. 5–6 and Note S3.

| Cohort and contrast | Estimator | Sample size | Effect | 95% CI / AP range | $p$-value ($q$) |
| --- | --- | --- | --- | --- | --- |
| Durban Clade C: HLA-B vs. C | Two-way FE OR ratio | 110 donors, 26,620 pairs | 3.28 | 1.72 to 6.25 | 0.00030 (0.00060) |
| Durban Clade C: HLA-B vs. A | Two-way FE OR ratio | 110 donors, 26,620 pairs | 2.23 | 1.45 to 3.43 | 0.00028 (0.00060) |
| Durban Clade C: HLA-C1 vs. C2 | Two-way FE OR ratio | 110 donors, 26,620 pairs | 1.36 | 0.61 to 3.02 | 0.446 (0.626) |
| Boston Clade B: HLA-B vs. C | Two-way FE OR ratio | 64 donors, 20,224 pairs | 2.77 | 1.86 to 4.13 | $5.39 \times 10^{-7}$ ($1.62 \times 10^{-6}$) |
| Boston Clade B: HLA-B vs. A | Two-way FE OR ratio | 64 donors, 20,224 pairs | 1.45 | 1.02 to 2.06 | 0.0406 (0.0487) |
| Boston Clade B: HLA-C1 vs. C2 | Two-way FE OR ratio | 64 donors, 20,224 pairs | 0.88 | 0.55 to 1.40 | 0.582 (0.874) |
| ART reservoir (Tan): HLA-C2 | $\Delta \log_{10}$ unique intact | 104 ART donors | −0.360 | −0.582 to −0.138 | 0.00174 (0.00697) |
| ART reservoir (Tan): HLA-B Bw4 | $\Delta \log_{10}$ unique intact | 104 ART donors | −0.379 | −0.611 to −0.148 | 0.00156 (0.00623) |
| ART reservoir (Tan): $KIR2DL1^+$ NK | Spearman $\rho$, intact | 42 phenotyped donors | −0.374 | −0.631 to −0.071 | 0.0147 (0.0856) |
| $EBV^+$ Hodgkin: E*01:03/*01:03 | Cond. OR vs. asymp. | 18/25 vs. 25/96 | 7.16 | 2.50 to 22.85 | $3.81 \times 10^{-5}$ ($7.62 \times 10^{-5}$) |
| $EBV^+$ Hodgkin: $HCMV^+$ $KLRC2^{wt/wt}$ | Cond. OR vs. asymp. | 0/25 vs. 29/96 | 0.00 | 0.00 to 0.404 | 0.00051 (0.00102) |
| $EBV^+$ non-Hodgkin: E*01:03/*01:03 | Cond. OR vs. asymp. | 26/38 vs. 25/96 | 6.06 | 2.52 to 15.34 | $9.16 \times 10^{-6}$ ($2.20 \times 10^{-5}$) |
| $EBV^+$ non-Hodgkin: $HCMV^+$ $KLRC2^{wt/wt}$ | Cond. OR vs. asymp. | 0/38 vs. 29/96 | 0.00 | 0.00 to 0.258 | $3.11 \times 10^{-5}$ |
| Post-transplant PTLD: E*01:03/*01:03 | Cond. OR vs. no PTLD | 25/36 vs. 21/144 | 13.03 | 5.29 to 34.19 | $3.16 \times 10^{-10}$ ($4.73 \times 10^{-10}$) |
| Adult IM: E*01:01/*01:01 | Cond. OR vs. asymp. | 308/412 vs. 39/206 | 12.62 | 8.24 to 19.67 | $3.71 \times 10^{-41}$ ($4.45 \times 10^{-40}$) |
| Pediatric IM: E*01:01/*01:01 | Cond. OR vs. asymp. | 121/166 vs. 39/206 | 11.42 | 6.87 to 19.24 | $1.68 \times 10^{-26}$ |
| Lung-tx HCMV: E*01:03/*01:03 | Cond. OR, high vs. no/low | 10/68 vs. 18/69 | 0.49 | 0.18 to 1.24 | 0.138 (0.348) |
| UKB MS: E*01:01/*01:01 × IM | Mult. HR ratio / AP | 487,144 (10 profiles) | 2.70–2.73 | AP = 62.4%–66.0% | Model $p < 0.001$ |
| UKB MS: E*01:01/*01:03 × IM | Mult. HR ratio / AP | 487,144 (10 profiles) | 1.65–1.66 | AP = 38.8%–41.8% | Model $p < 0.001$ |

**Table S6. Public structural, immunopeptidomic, receptor-screening, clinical cohort, and software provenance.** Catalog of primary public data sources and reproducible software environments used across all four modalities. Related to Table 1 and Materials and Methods.

| Reagent or resource | Source | Identifier |
| --- | --- | --- |
| *Deposited structural, immunopeptidomic, and receptor-screening data* | | |
| Human ternary TCR–pHLA, KIR–pHLA, and CD94/NKG2A–pHLA-E structures (577 screened; 273 verified assemblies $\leq 3.5$ Å, including representative 1AO7, 1EFX, 3VH8, 3CDG, and sensitivity entry 3CII) | Research Collaboratory for Structural Bioinformatics (RCSB) PDB; TCR3d [3] | https://www.rcsb.org/; Table S1 and repository assembly catalog |
| Mono-allelic human HLA-A, HLA-B, and HLA-C eluted MS immunopeptidomes (95 cell-line sheets; 92 classical alleles; 105,555 unmodified 9-mers) | Sarkizova et al. [4] | Supplementary Tables 1 and 3; MassIVE MSV000084172 |
| Mono-allelic K562 HLA-A and HLA-B eluted MS immunopeptidomes (25 alleles with $N \geq 500$; 26,508 unmodified 9-mers) | Pyke et al. [5]; IEDB [6] | PMID 36796642; PRIDE PXD023064 |
| Independent HLA-C (C*05:01, C*06:02, C*07:02) and HLA-E*01:03 eluted MS datasets (TAP-deficient Lampen et al.; soluble HLA-E Celik et al.; 1,995 unmodified 9-mers) | Lampen et al. [7]; Celik et al. [8]; Mobbs et al. (PMID 28855257); Kaur et al. [9] | PMIDs 22898188, 26552660, 28855257, 28649982; IEDB MHC export |
| Combinatorial P7×P8 KIR2DL1/2/3 and KIR2DS1/4 peptide-selectivity arrays on HLA-C (9 panels; 3,249 measured cells) | Sim et al. [10]; AlShafey et al. [11] | DOI: 10.1126/sciimmunol.adh1781; https://github.com/AbdallahAlShafey/KIRLinguist; Zenodo 10.5281/zenodo.18932421 |
| Measured P7×P8 KIR3DL1 functional inhibition panels on HLA-B*57:01 (92 cells) and HLA-A*24:02 (103 cells) | Saunders et al. [12]; AlShafey et al. [11] | DOI: 10.1093/jimmun/vkaf003 |
| High-throughput HLA-E*01:03 yeast-display peptide selections for CD94/NKG2A and CD94/NKG2C (Rounds 0–4; 9-mer and 10-mer libraries) | Huisman et al. [13] | Supplementary Data 1 (MOESM3); https://github.com/birnbaumlab/Huisman-et-al-2023 |
| Human classical HLA-A/B/C/G signal-peptide VL9 panel and MHC/T-cell assay records | Lin et al. [14]; IEDB [6] | PMID 37264229; https://www.iedb.org/ |
| *Public human immunogenetic and clinical cohorts* | | |
| Durban Clade-C whole-proteome HIV-1 ELISpot cohort (110 informative 4-digit donors; 242 informative OLPs; 26,620 pairs) | Kiepiela et al. [15]; LANL HIV Immunology Database | LANL Immunology Study 4 |
| Boston Clade-B whole-proteome HIV-1 ELISpot cohort (64 informative donors; 316 informative OLPs; 20,224 pairs) | Frahm et al. [16]; LANL HIV Immunology Database | LANL Immunology Study 1 |
| Long-term ART-treated HIV-1 intact proviral reservoir and NK phenotyping cohort ($n = 104$ donors; $n = 42$ NK-phenotyped) | Tan et al. [17] | DOI: 10.1038/s41590-026-02637-w; Source Data MOESM4–MOESM16 |
| $EBV^+$ Hodgkin/non-Hodgkin lymphoma ($n = 63$ vs. 96), PTLD ($n = 36$ vs. 144), infectious mononucleosis ($n = 412$ adult and 166 pediatric cases), and lung-transplant HCMV ($n = 137$) cohorts | Vietzen et al. [2, 18, 19] | PMCIDs PMC8092275, PMC10324562, PMC10651774 |
| UK Biobank HLA-E*01 × infectious mononucleosis multiple sclerosis cohort ($N = 487,144$; 2,491 MS cases; 20 interaction strata) | Nova et al. [20] | DOI: 10.1111/ene.70131; Supplement S007 |
| *Software and algorithms* | | |

| Reagent or resource | Source | Identifier |
| --- | --- | --- |
| Gemmi and Biopython structural parsers & Shrake–Rupley SASA engine | Wojdyr [21]; Cock et al. [22] | https://gemmi.readthedocs.io/; https://biopython.org/ |
| MHCflurry 2.2.0 (frozen matched-budget calibration for OLP screens) | O’Donnell et al. [23] | https://github.com/openvax/mhcflurry |
| Python 3.12, NumPy, SciPy, pandas, statsmodels, openpyxl, pytest | Python Software Foundation | https://www.python.org/ |
| R 4.x, knitr, rmarkdown, reticulate, ggplot2, patchwork, kableExtra | R Core Team | https://www.r-project.org/ |
| Reproducible Python package and sequential R Markdown walkthrough suite | This paper | https://github.com/AsiaeeLab/keystone-nk-pincer |

[4] Siranush Sarkizova, Susan Klaeger, Phuong M. Le, Letitia W. Li, Giacomo Oliveira, Hasmik Keshishian, Christina R. Hartigan, Wandi Zhang, David A. Braun, Keith L. Ligon, Pavan Bachireddy, Ioannis K. Zervantonakis, Jennifer M. Rosenbluth, Tamara Ouspenskaia, Travis Law, Sune Justesen, Jonathan Stevens, William J. Lane, Thomas Eisenhaure, Guang Lan Zhang, Karl R. Clauser, Nir Hacohen, Steven A. Carr, Catherine J. Wu, and Derin B. Keskin. A large peptidome dataset improves HLA class i epitope prediction across most of the human population. *Nature Biotechnology*, 38(2):199–209, 2020. doi: 10.1038/s41587-019-0322-9.

[5] Rachel Marty Pyke, Datta Mellacheruvu, Steven Dea, Charles Abbott, Simo V. Zhang, Nick A. Phillips, Jason Harris, Gabor Bartha, Sejal Desai, Rena McClory, John West, Michael P. Snyder, Richard Chen, and Sean Michael Boyle. Precision neoantigen discovery using large-scale immunopeptidomes and composite modeling of MHC peptide presentation. *Molecular & Cellular Proteomics*, 22(4):100506, 2023. doi: 10.1016/j.mcpro.2023.100506.

[6] Randi Vita, Nina Blazeska, Daniel Marrama, Deborah Shackelford, Leora Zalman, Gabriele Foos, Laura Zarebski, Kenneth Chan, Brian Reardon, Sidne Fitzpatrick, Matthew Busse, Sara Coleman, Caitlin Sedwick, Lindy Edwards, Catriona MacFarlane, Marcus Ennis, Sebastian Duesing, Jason Bennett, Jason Greenbaum, Marcus De Almeida Mendes, Jarjapu Mahita, Daniel K Wheeler, Jason R Cantrell, James A Overton, Darren A Natale, Alessandro Sette, and Bjoern Peters. The immune epitope database (IEDB): 2024 update. *Nucleic Acids Research*, 53(D1):D436–D443, 2025. doi: 10.1093/nar/gkae1092.

[7] Margit H. Lampen, Chopie Hassan, Marjolein Sluijter, Annemieke Geluk, Karin Dijkman, Jennifer M. Tjon, Arnoud H. de Ru, Sjoerd H. van der Burg, Peter A. van Veelen, and Thorbald van Hall. Alternative

peptide repertoire of HLA-E reveals a binding motif that is strikingly similar to HLA-A2. *Molecular Immunology*, 53(1-2):126–131, 2013. doi: 10.1016/j.molimm.2012.07.009.

[15] Photini Kiepiela, Kholiswa Ngumbela, Christina Thobakgale, Dhanwanthie Ramduth, Isobella Honeyborne, Eshia Moodley, Shabashini Reddy, Chantal de Pierres, Zenele Mncube, Nompumelelo Mkhwanazi, Karen Bishop, Mary van der Stok, Kriebashnie Nair, Nasreen Khan, Hayley Crawford, Rebecca Payne, Alasdair Leslie, Julia Prado, Andrew Prendergast, John Frater, Noel McCarthy, Christian Brander, Gerald H Learn, David Nickle, Christine Rousseau, Hoosen Coovadia, James I Mullins, David Heckerman, Bruce D Walker, and Philip Goulder. CD8+ T-cell responses to different HIV proteins have discordant associations with viral load. *Nature Medicine*, 13(1):46–53, 2007. doi: 10.1038/nm1520.
